# Inhomogeneity underlies misalignment between single-neuron and population measurements of neural activity during human object recognition

**DOI:** 10.64898/2026.12.02.770960

**Authors:** Austin Brotman, Varun Wadia, Chrystal M. Reed, Jeffrey M. Chung, Lisa M. Bateman, David J. Bonda, Adam N. Mamelak, Ralph Adolphs, Ueli Rutishauser

## Abstract

Fusing single-neuron and population-level data into an integrated understanding of neural responses in humans is challenged by the rarity of obtaining both types of data in the same patients. As such, most questions are studied using single-neuron responses in animals combined with more mesoscopic measures in humans. In the domain of visual object perception, fMRI and ECoG have revealed anatomically segregated representations, while single-unit recordings argue for a much more distributed feature representation. To understand the source of these differences, we recorded single neurons (812 neurons), local field potentials (LFP, 675 session-channels, 266 unique wires), and fMRI-BOLD responses in the ventral temporal cortex (VTC) of the same 27 (15 fMRI) human patients while they performed an object perception task. Our analyses reveal previously described agreements between microscopic and mesoscopic measures but also critical disagreements. Like VTC neurons, LFP responses in the high gamma band are well-modelled by a distributed axis code which we used to predict responses to individual features and subsequently reconstruct stimuli. Despite this, LFP does not serve as an adequate proxy for neurons because inhomogeneity of single-neuron tuning drives misalignment between feature encoding in LFPs and single neurons. Similarly, for a given category, selective neurons were found outside fMRI-selective patches. These neurons carried information sufficient for within-category reconstruction of stimuli at levels comparable to those within fMRI-selective patches. Our findings demonstrate that information represented at the level of single neurons can become invisible to coarser population measures and thus a complete understanding of complex phenomena like object representation requires single-neuron resolution.

## 2 Introduction

The diversity of recording methods used in cognitive neuroscience presents an alignment challenge due to their profound differences in spatiotemporal resolution as well as biological mechanism. Functional magnetic resonance imaging (BOLD-fMRI) makes up vastly more human data than invasive recording techniques [1]) but relies on slow hemodynamic responses with limited spatial resolution (1̃ second and 1̃ cubic millimeter). Invasive electrophysiological recordings, on the other hand, have much higher resolution, but are rare in humans as they are only available if clinically justified. Furthermore, most human studies are limited to intracranial electroencephalography (iEEG) and electrocorticography (ECoG), which measure the aggregate activity of large populations of neurons [2–4]. Only a small subset of patient studies provide direct recordings of single neurons. The scarcity of human single-unit data together with even scarcer opportunities to compare such data with population-level recordings in the same participants has done little to challenge the assumption that aggregate measures of neural activity simply reflect the summed activity of the single-neuron responses underlying them [5]. Here, for the first time, we directly test and quantify this assumption by recording single-neuron responses, local field potentials (LFP) and fMRI in the ventral temporal cortex the same patients (Fig. 1).

**Figure 1:**
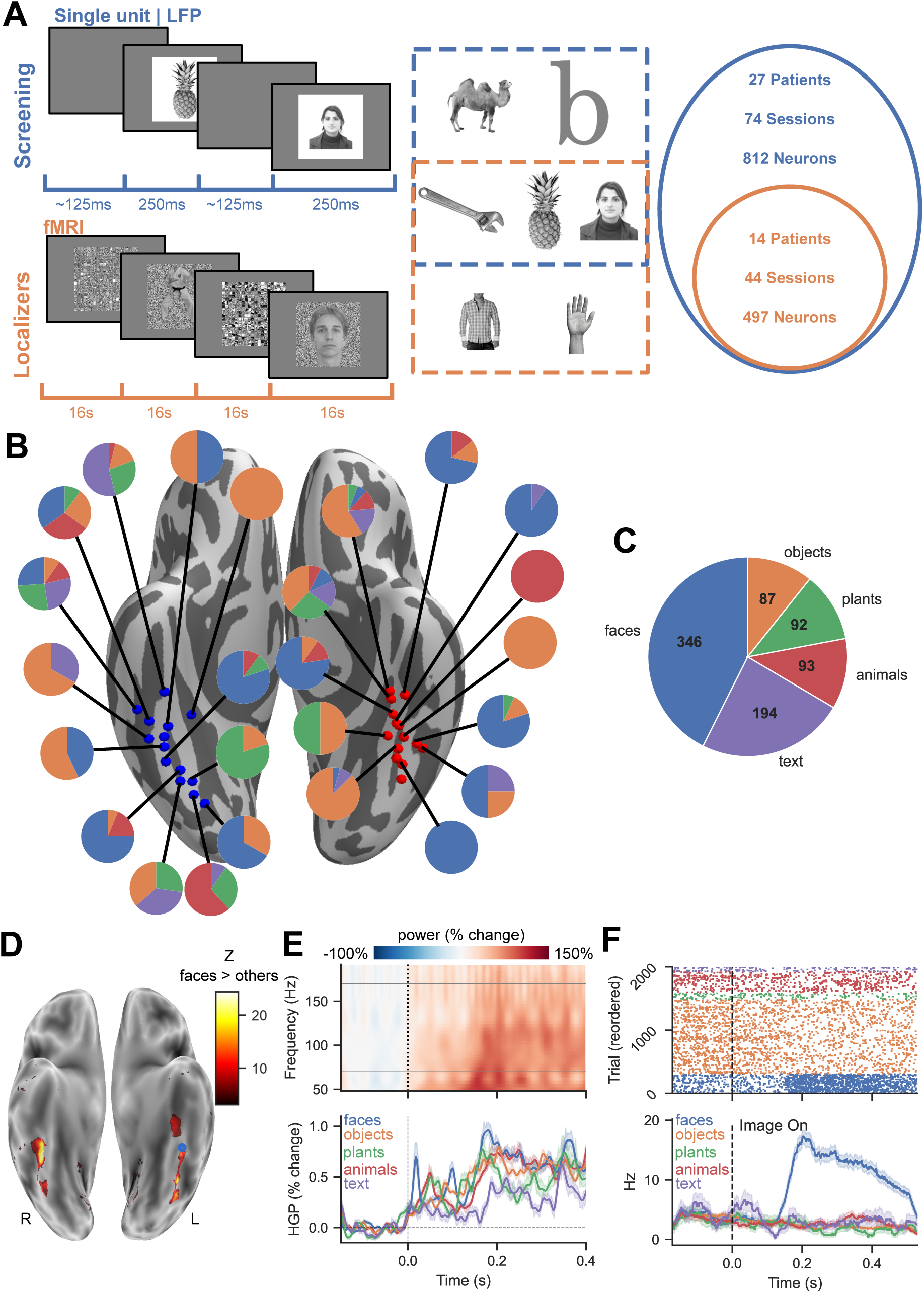
Visually selective responses in human VTC. **(A)** Task and data overview. Patients performed two tasks - a localizer task (orange) preoperatively and a screening task (blue) postoperatively. During the localizer task, patients viewed 96 images drawn from face, object, plant, body, hand, or scrambled categories (16 images of the same category per block) in an MRI scanner. All images were presented with white noise backgrounds on a gray screen while the patient fixated centrally. Patients completed 3 runs of the localizer task. In the screening task, 500 grayscale images with white backgrounds were displayed on a gray screen for 250 ms with the inter-trial interval jittered between 100-150 ms. Images were drawn from face, object, plant, text and animal categories, and subtended 6-7 visual degrees during presentation. At random intervals (min interval: 2 trial, max interval: 80 trials) patients answered a yes-no catch question about the image that came before it. Of the 27 patients who completed the screening task, 16 (15 after QC) also completed the localizer task preoperatively. **(B)** Implant locations of patients who completed both tasks plotted on the cortical surface. Locations were determined by interpolating the manually located electrode coordinate to the nearest point on the patient’s native surface before warping to the fsaverage surface. Implants in both hemispheres fall on or near the fusiform gyrus. Pie charts show the proportion of neurons found on their respective electrodes that were selective for each category. **(C)** Maximum response category of all recorded neurons, pooled across patients. **(D)** Inflated surface overlaid with the z-score parametric statistical map resulting from faces vs. all contrast after first-level modeling of fMRI data from P92CS. Values are thresholded at the one sided FDR cutoff (*q* = 0.01) of *z* = 3.11. Putative face region can be seen along the ventral surface. Identified implant location overlaid in blue. **(E)** Spectrogram and category-averaged timecourse of high gamma power computed for an example channel from the electrode identified in (D) **(F)** Example PSTH and raster of a face-selective neuron identified on the channel in (E).

In non-human primates, electrophysiological studies report moderate correspondence between single-neuron spiking and simultaneously recorded local field potentials [6–14], though debate persists regarding how proximally to the recorded neurons the LFP signal originates [15–18]. The correspondence between BOLD-fMRI and electrophysiological recordings of single-units and the LFP is complex and little understood. Across studies, the BOLD signal is better correlated with gamma-range LFPs than with single-unit spiking [7, 12, 19, 20], which is expected given the larger metabolic demands that underlie field potentials as compared to action potentials [2, 3, 21]. Also, prior work consistently finds evidence for a positive relationship between the BOLD response and electrophysiological activity in the high frequency bands across tasks and species. In contrast, the relationship between BOLD-fMRI and low frequency LFP activity varies strongly as a function of recording site and task [7, 22–31].

Some of the clearest examples of disagreements between modalities come from the human ventral temporal cortex (VTC), where both fMRI and iEEG provide complementary evidence for anatomically well delineated representations of visual object category information [27, 28, 32–36]. By contrast, the relationship between fMRI and single-neuron responses is complex and little understood [20, 22, 26, 37, 38]. Prior work has demonstrated both the availability of some visual features in single-units but not BOLD response [39], and the presence of others in both BOLD response and LFP but not single-unit responses [7, 37]. Given the clear mapping of stimulus categories to population-level responses in VTC, we chose this part of the brain to examine the relationship between single units, LPF, and BOLD-fMRI in the same patients.

A second reason for our choice of VTC and visual stimuli such as faces was the existence of a model that permits quantitative characterization of the relationship between neuronal responses and visual stimuli. While initially demonstrated in non-human primates, the so-called axis model [40–42] has recently been validated in the human brain as well [43]. This model proposes that each neuron responds as a function of a weighted sum of high-level visual features with the weights that best explain the neuron’s firing termed the neuron’s “preferred axis”. Within a population of single neurons, this approach allows for an efficient and flexible representation of objects based on the features that distinguish them.

We examined two primary open questions:

1. Can the axis model be used to describe population measures of neural activity? The model has to date only been used with single-neuron responses; here we extend it to LFP responses and use this shared feature space to compare feature tuning across modalities.
2. Does the anatomically segregated representation of object selectivity in VTC found with fMRI align with single-neuron responses? We obtain both measures in the same patients to enable a direct comparison.

We asked these questions using a dataset consisting of paired single unit and local field potential (LFP) data recorded during a visual object perception task. For a subset of the patients, we additionally collected fMRI data during a high-level object localizer (in a separate session). We find that (1) the degree of alignment between single neurons and LFP responses is predicted from the homogeneity of the single-neuron populations, and (2) despite fMRI predicting aggregate category preference, populations of single neurons support within-category feature reconstruction even when located well outside of cortical regions with a strong fMRI response to the category of interest.

## 3 Results

### 3.1 Dataset, experiment, and modality-specific responses

We focused our investigation on ventral temporal cortex (VTC) because neurons in this region of the human temporal lobe have robust feature-specific responses to visual stimuli. Data were collected using Screening and Localizer tasks (Fig. 1A), providing paired measures of visual responses across single units, LFP, and, in a subset of patients and in separate sessions, fMRI.

For recording purposes to localize the onset location of epileptic seizures, each patient had 1-2 hybrid depth electrodes [44] implanted in VTC. A bundle of 8 wires (channels) project from the tip of an electrode and are spaced so as to enable the recording of multiple isolated single neurons, in addition to LFP. We refer to these wires as channels. We collected data from 675 (266 unique) channels across 27 patients over a total of 74 sessions. Across these recordings, 812 well-isolated single neurons were identified (Methods 6.4). During each session, patients completed the Screening task, in which they were shown a series of 500 grayscale images repeated 4 times each in a random order, for a total of 2000 trials (Fig. 1A, see Methods 6.2.2 for details). Equal numbers of images were drawn from “face”, “text”, “animal”, “object”, and “plant” categories. Catch questions were presented at random intervals to ensure attention, and patients correctly answered 78% of probes on average (min 50%, max 100%; no sessions were excluded on the basis of catch question scores).

For 16 patients, we also recorded 2-3 runs of an fMRI-based category localizer prior to implantation (the Localizer task, Fig. 1A, see Methods 6.2.1 for details). After quality control, 15 were used for analyses. Patients were shown 16 s blocks alternating between categories of images (“face”, “object”, “plant”, “body”, and “hand”) and scrambled blocks. These 15 patients yielded a subset of 499 neurons recorded across 46 Screening-task sessions.

We confirmed that all three response modalities (single-unit, LFP, and fMRI) showed category-selective responses consistent with prior literature (Fig. 1B-F). We observed robust face-selective fMRI responses in VTC of most patients, with the number of face patches varying by patient (Fig. 1B, D). Similar patches were present for the other visual object categories shown during the Localizer task. LFP and single-unit responses recorded during the Screening task also showed category-selective responses, including selective high-gamma responses and single-neuron firing patterns (Fig. 1E-F).

Together, these analyses establish that the collected single-unit responses, LFPs, and BOLD-fMRI activation all captured visually selective signals in overlapping regions of human VTC. In the analyses below, we use standard modality-specific summaries of these signals: general linear model (GLM) effect-size estimates for the BOLD response, high-gamma power (HGP) for LFP, and binned spike-counts for single units. We used these summary measures to investigate the two primary questions we summarized at the end of the Introduction.

### 3.2 The high gamma response is tuned to axes in feature space

We next sought to test whether the axis model accurately describes LFP activity, as has previously been shown for VTC neurons [43]. This question was motivated by the observation that a preferred axis with sufficient explanatory power would allow us to compare modalities using their tuning in a shared feature space.

To parameterize our stimulus space, we followed the procedure described in Wadia et al. [43]. Briefly, we passed each of our 500 stimulus images through AlexNet [45], a convolutional deep neural network. We extracted the fc6 activations for each image and performed PCA on the matrix of activations, from which we retained the top 20 PCs (together explaining 64.39% of embedding variance). This number was chosen because it maximized out of sample prediction of firing rates and reconstruction of stimulus images (Fig. S2A-F). Each of the 20 PCs serves as a dimension for specifying a high-dimensional image space, within which each stimulus image corresponds to a unique location. We confirmed that the axis model predicts the firing rates of the neurons we report (Methods 6.5.4, Fig. S2A) before turning our attention to the LFP response.

For each channel, we fit a “preferred axis” that captures the set of features that modulate high gamma power during the viewing period. More precisely, we find the weighted combination of the 20 PCs of image space that best predicts the LFP activity on the channel in response to the viewed images (see Methods 6.5.4 for details). In the case where data were collected from the same channel in more than one session, separate axes were fit for each session. An example axis tuned channel is shown in Figure 2B. This channel showed monotonically increasing response magnitude as a function of the image’s projection onto the channel’s preferred axis (Fig. 2B, top marginal) as well as an unchanging response as a function of projection onto an orthogonal axis (Fig. 2B, left marginal). These relationships were confirmed as significant (*p <* 0.001, permutation test) and not significant (*p* = 0.751, permutation test), respectively, as shown in the right subplots of Figure 2B. This channel thus demonstrated the same geometric relationship to the stimulus space as has been described for single neurons.

**Figure 2:**
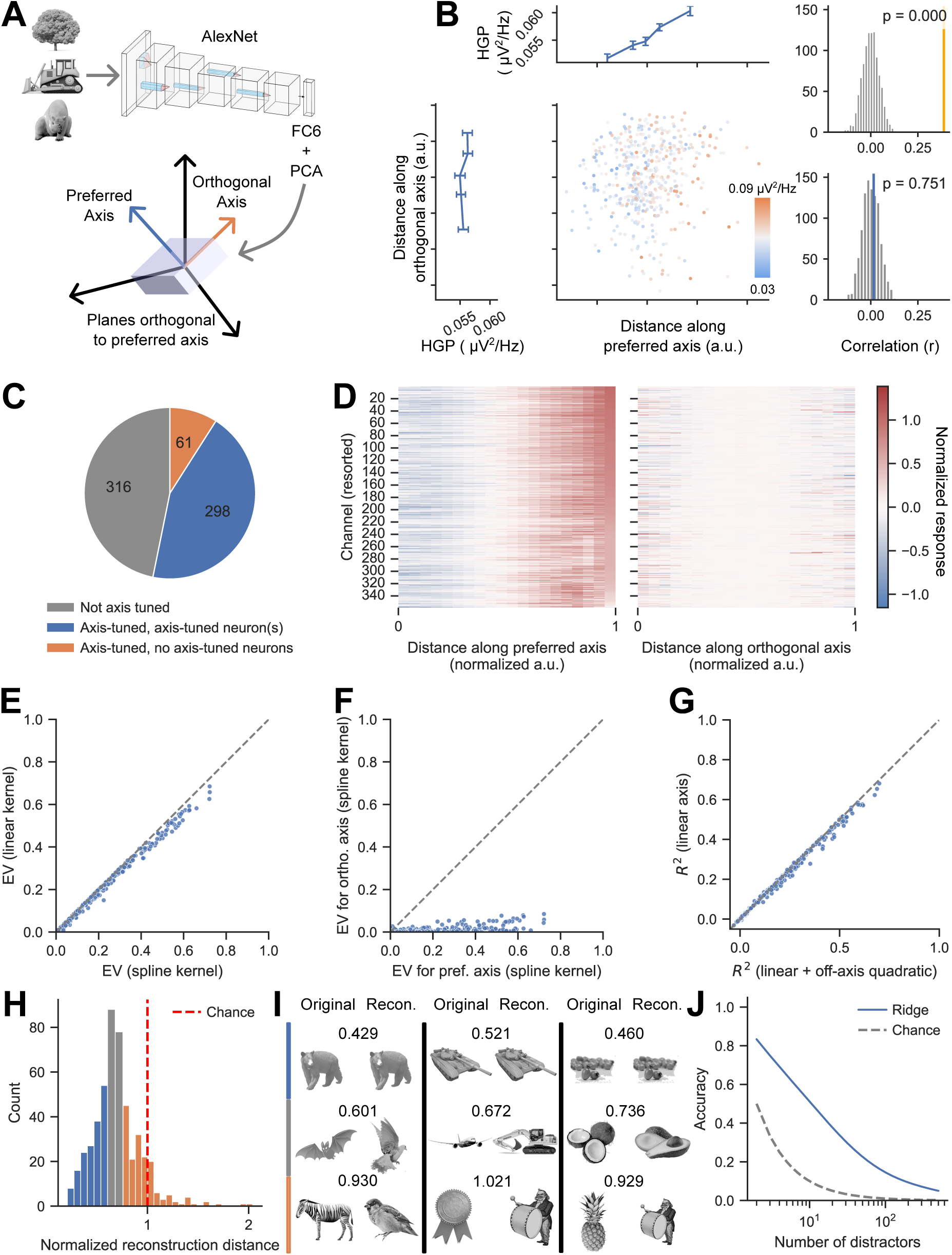
Axis model describes LFP visual responsiveness. **(A)** Procedure for parameterizing stimuli and fitting preferred axes. Stimuli were parameterized by extracting the fc6 activations during a forward pass of AlexNet before extracting the top 20 features using PCA. The preferred axis of each channel is then fit using the spike triggered average technique described in Methods. **(B)** Example axis tuned channel. Scatter shows 500 stimuli colored by mean high gamma response with points plotted using their projection onto the channel’s preferred axis and principal orthogonal (most explained residual variance) axis on the x and y dimensions, respectively. (Top marginal) Mean response as a function of distance along the channel’s preferred axis. Average high gamma power was divided into 5 equally sized bins based on distance along the channel’s preferred axis. Line displays mean within bins, error bars show SEM. (Left marginal) Mean response as a function of distance along the channel’s principal orthogonal axis. Average high gamma power was divided into 5 equally sized bins based on distance along the channel’s principal orthogonal axis. Line displays mean within bins, error bars show SEM. (right panels) Correlation between projection onto the cell’s preferred axis (vertical line) is significantly greater (*p*¡0.001) than expected from the null distribution computed by shuffling responses before calculating the preferred axis (gray distribution). **(C)** 359 of 675 total channels show significant axis tuning. Of 359 channels that show significant axis tuning, 298 show axis tuned neurons. **(D)** Population high gamma power as a function of distance along each channel’s preferred (left) and principal orthogonal (right) axes. Each row is a channel (n=359) with responses mean centered and scaled by maximum value individually for each channel. We observe a monotonic increase in response along the channel’s preferred axis and no systematic change along the principal orthogonal axis.**(E)** Cross-validated model comparison of linear (axis) and nonlinear (cubic spline) relationships between projections and observed responses (n=359). Negligible improvement using the spline model indicates the relationship between projection and observed responses is well captured linearly. **(F)** Cross-validated prediction of observed responses via cubic spline using projection onto preferred and principal orthogonal axes (n=359). Low predictive power using the principal orthogonal axes indicates no nonlinear tuning along the orthogonal dimension. **(G)** Cross-validated prediction of observed LFP responses using projections of stimuli onto a channel’s preferred axis or projections onto the preferred axis supplemented with the first- and second-order combinations of projections onto all non-preferred axes (n = 359, Methods 6.5.5). The negligible benefit offered by including non-preferred axes (linear and nonlinear) or their interactions suggests that our use of the axis model does not discard substantial information. **(H)** Quantification of decoding accuracy using distance between the reconstructed feature vector the target stimulus divided by the mean distance to non-target stimuli (see methods). Normalized distance ≤ 1 is better than chance. 450/500 images were reconstructed with a distance ≤ 1, mean reconstruction distance was 0.701. **(I)** Example original and reconstructed images ordered by quality. Example reconstructions were created by selecting the image of the nearest neighbor to the reconstructed vector in image space. Rows are colored by reconstruction distance quantile, columns denote original image category. Each pair is labeled with its associated reconstruction distance. **(J)** Average decoding accuracy as a function of the number of distractor images drawn from the dataset (solid) alongside accuracy expected by chance (dashed). Accuracy for a given image with *k* distractors was found by computing the distance between the reconstruction and all stimulus images, then computing the analytical probability that the reconstructed image was closer to the true image than *k* randomly selected distractors.

These conditions, namely a significant correlation between the channel’s response and the predictions of the preferred but not principal orthogonal axis, held across 359 of the 675 channels (53.2%) we recorded across all sessions (Fig. 2C). Each of these channels demonstrated the same monotonically increasing response along a preferred axis and flat response along its principal orthogonal axis (Fig. 2D, see Methods 6.5.4 for principal orthogonal axis definition). Comparing these results to a one-way Welch ANOVA test for category tuning, we find 432 category tuned channels (Fig. S3A). Of these category-tuned channels, 346 also exhibited significant axis tuning. We compared the goodness of fit for the 346 channels demonstrating both category and axis tuning by fitting ridge regression models to predict the channels’ responses using either the 20 PCs of image space or the image category and evaluated these models using 10-fold cross validation. We found that the axis model (median *R*^2^ = 0.15) performed significantly better at the population level than the category model (median *R*^2^ = 0.11; Wilcoxon signed-rank, *W* = 15, 323, *p* = 3.00 × 10^−15^; Fig. S3B). The remaining 86 category-tuned channels were poorly predicted by either the axis model (median *R*^2^ = 0 IQR [-0.01, 0.01]) or category model (median *R*^2^ = 0.01 IQR [0.00, 0.02], Fig. S3C).

The axis model specifies a linear relationship between the projection of an image onto a channel’s preferred axis and that channel’s true response. Having selected our population of axis tuned channels such that this relationship was significant, we assessed a nonlinear relationship between these quantities to ensure we did not miss a large amount of residual variance. For each axis-tuned channel, we fit a cubic spline kernel between the stimulus projections and channel responses. Such a kernel would capture a variety of possible smooth, nonlinear relationships between these quantities. We found that a spline kernel provides little benefit for describing the relationship between projections onto preferred axes and true responses (Fig. 2E). Furthermore, we found that similar use of a spline kernel to fit the relationship between stimulus projections onto the channels’ principal orthogonal axes and the associated LFP responses does not explain a large amount of residual variance (Fig. 2F). To comprehensively confirm that we did not miss substantial off-axis tuning, we compared the out-of-sample *R*^2^ when predicting observed LFP responses using only stimulus projections onto a channel’s preferred axis, and the projection onto the preferred axis combined with all second-order combinations of projections onto non-preferred axes (Methods 6.5.5). This test would capture linear or nonlinear tuning along any of the non-preferred axes or their interactions. Again, we see little benefit from including terms beyond the channel’s preferred axis (Fig. 2G). This indicates that the flat tuning described along the orthogonal axes is not merely nonlinear tuning that a linear model fails to capture.

### 3.3 LFP responses enable stimulus reconstruction

The linear relationship between the feature space and channels’ LFP responses enabled an inverse mapping, from LFP responses to image features, as previously reported for axis-tuned single neurons [41–43]. At the population level, the axis model implies that the responses of all channels are a linear function of a stimulus’s 20 PC coordinates, with each channel’s preferred axis forming one row of the weight matrix. To invert this relationship, we trained a ridge regression model to predict the 20 image features from the population responses (Methods 6.5.6). We confirmed that our results regarding this inverse map hold when using the population pseudoinverse method used by previous authors as well (Fig S5A-C) [41, 43].

We applied this model to reconstruct each of the 500 stimulus images from the 359 axis-tuned LFP channels using cross-validated ridge regression (Methods 6.5.6). For each image, we computed the Euclidean distance between the reconstructed and true feature vectors in the 20-dimensional image space, normalized by the mean distance from the reconstruction to all non-target images. A normalized distance below 1 therefore indicates better-than-chance reconstruction. The mean normalized distance was 0.70, and 450 of 500 images (90.0%) fell below 1 (Fig. 2H). Visualizing our reconstructions using the nearest neighbors of our reconstructed vectors sampled across the range of reconstruction quality, we see that many reconstructions share visual features with the true images (Fig. 2I). We further quantify this decoding using a distractor analysis, finding that our reconstructed image is closer to the true image than available distractor images at a rate greater than would be expected by chance across all distractor counts (Fig. 2J, Methods 6.5.6).

Not only does the axis model describe the activity of our LFP channels, but our reconstruction analysis indicates that the linear relationship between stimuli and responses preserves substantial information about the stimulus space.

### 3.4 Homogeneity predicts LFP-neuron alignment

Having validated the axis framework as a model of LFP responses in VTC, we leverage this shared tuning space to bridge between LFP responses and the local single-neuron populations. Characterizing the activity of a population of neurons, as LFP is often understood to do [2], using a single measure presents an inescapable problem: a single variable summarizing multiple variables must necessarily discard information to the extent that these are uncorrelated. As such, we hypothesized that LFP tuning would best reflect the tuning of the underlying single-neuron population when that underlying population displayed tuning across correlated features (homogeneous populations) and thus captured fewer independent variables.

We compared single-unit and LFP tuning by including only channels with at least two simultaneously recorded axis-tuned neurons (to be able to test homogeneity) *and* an axis-tuned LFP response to ensure our measures validly capture tuning of the LFP signal. Channels with homogeneous single-neuron populations are those where all axis-tuned neurons have similar orientations in feature space. In contrast, inhomogeneous channels are those where axis tuned neurons have different orientations (Fig.3A). To quantify similarity, we measured the angle between preferred axes in feature space (Methods 6.5.7). This ranges from 0^◦^ to 180^◦^, with 0^◦^ indicating identical tuning, 90^◦^ indicating the neurons are tuned to orthogonal directions in feature space, and 180^◦^ indicating tuning to identical feature set with opposite polarity of response. Measuring homogeneity as the average pairwise angle between all unique within-channel neuron pairs (*n* = 154 channels with ≥ 2 simultaneously recorded axis-tuned neurons), neurons on the same channel were more similar than would be expected by chance given a null constructed from 1000 pairs of axes selected from different channels (Mann–Whitney U = 26,383, *p* = 1.77 × 10^−39^, rank-biserial *r* =.657; *n* = 154 within, 1000 between), but a subset of channels showed substantial inhomogeneity as indicated by large angles (Fig. 3B).

**Figure 3:**
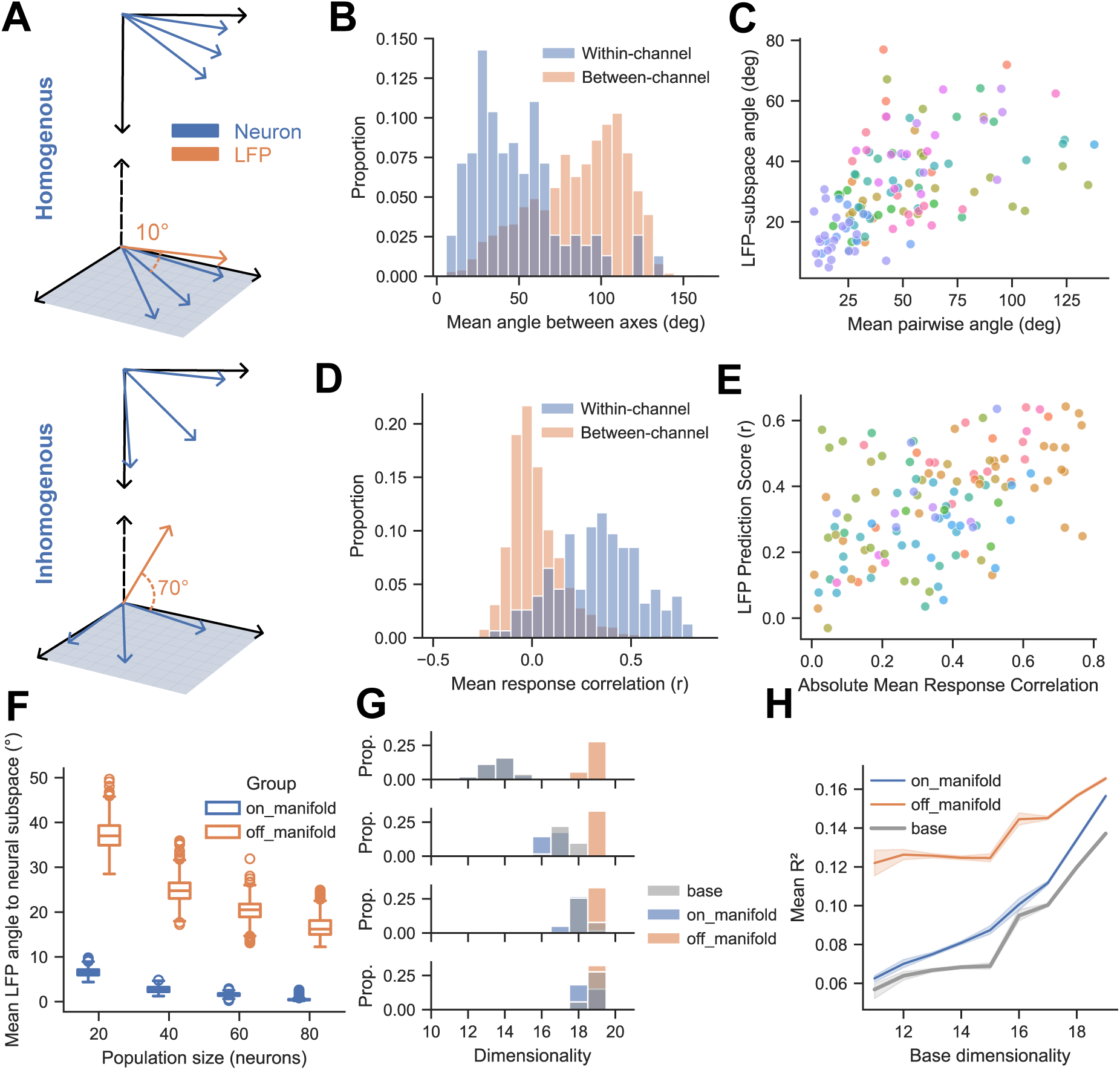
Homogeneity predicts tuning alignment. **(A)** The similarity of axis-tuned neurons can be quantified by the angle between the neurons’ preferred axes. This allows us to measure the homogeneity of groups of neurons, with smaller angles indicating more homogeneity and larger angles indicating inhomogeneity. Measurement of tuning alignment between LFP and simultaneously recorded neurons was computed by (1) estimating the subspace spanned by the axis-tuned cells by computing the singular value decomposition of the neuron population’s preferred axes assuming dimensionality equal to the number of neurons and (2) taking the angle between the preferred axis computed from high gamma power and the subspace of neurons. See Methods 6.5.8. **(B)** Histogram of mean pairwise angles between axis-tuned neurons on the same channel. Within-channel (blue) angles were calculated by enumerating all possible pairs of axis-tuned neurons recorded simultaneously from the same channel, calculating the angle between preferred axes for each pair, and averaging across all pairs within a channel (n=154 channels with ≥ 2 axis-tuned neurons). Between-channel distribution was constructed by calculating the angle between 1000 randomly sampled axis-tuned neuron pairs selected from different channels. Within channel angles are significantly smaller than between channel angles (Mann–Whitney U = 26,383, *p* = 1.77 × 10*^−^*^39^, rank-biserial *r* =.657; *n* = 154 within, 1000 between), indicating channels contain neurons that are more similarly tuned than expected by chance. **(C)** Scatter showing the angle between the high gamma preferred axis and the subspace spanned by simultaneously recorded neurons plotted against the mean angle between all neuron pairs on the channel (*n* = 130 channels). Colors denote patients. Positive relationship between the mean within-channel angle and the angle between the high gamma axis and the single-neuron population subspace (linear mixed effects model with electrode as random effect, main effect *β* = 0.178, CI=[0.035, 0.322] Wald *z* = 2.44, *p* = 0.015) suggests high gamma tuning becomes more dissimilar from underlying neurons as homogeneity decreases. **(D)** Histogram of mean pairwise response correlations calculated from neurons recorded simultaneously on the same channel. Within-channel (blue) response correlations were calculated by enumerating all possible pairs of neurons recorded simultaneously from the same channel, calculating the Pearson correlation for each pair, and averaging across pairs within a channel (n=154 channels with ≥ 2 axis tuned neurons). Between-channel distribution was constructed by calculating the Pearson correlation between 1000 randomly sampled neuron pairs where pairs were selected from different channels. Within-channel correlations were significantly greater than between channel correlations, indicating channels contain neurons that are more correlated than expected by chance. (Mann–Whitney U = 137,147, *p* = 5.12 × 10*^−^*^55^, rank-biserial *r* =-.781; *n* = 154 within, 1000 between). **(E)** Cross-validated prediction of high gamma power using simultaneously recorded neurons from the same channel (*n* = 130 channels), plotted as a function of mean within-channel correlation. Colors indicate patients. Positive relationship between within-channel correlation and accuracy of prediction (linear mixed effects model with electrode as random effect, main effect *β* = 0.340, CI=[0.156, 0.524] Wald *z* = 3.62, *p* = 3.00 × 10*^−^*^4^) indicates increased information overlap between single-neuron population responses and high gamma power as the homogeneity of single-neuron population activity increases. **(F-H)** Decoding from augmented pseudopopulations. We sampled 1000 pseudopopulations of each of {20, 40, 60, 80} neurons and augmented each base population (gray) with the *k* = 40 LFP channels with axes closest to the population’s estimated subspace (on-subspace group, orange) and furthest from the estimated subspace (off-subspace group, blue). See Methods 6.5.10. **(F)** Distributions of average angle between the preferred axes of added LFP channels and the subspace spanned by their associated base populations. For all population sizes, off-subspace populations had significantly larger angles between base populations and added LFP channels. **(G)** We calculate the dimensionality of populations as the number of singular vectors necessary to retain 99% of the singular value energy for the base, and on- and off-subspace populations. Histograms show the distribution of dimensionalities across sampled populations grouped by population size. The dimensionality of the base population increases with neuron count, saturating at 80 neurons. Augmenting base populations with off-subspace LFP channels increases the dimensionality of the final population by more than on-subspace neurons. The effect diminishes as the base population dimension matches that of image space. **(H)** Decoding performance as a function of the dimensionality of the underlying single-neuron population, combined across population sizes. Errors show 95% CI. Adding off-subspace LFP channels provides a greater improvement in decoding than on-subspace channels until base populations are approximately full rank.

At the population level, the preferred axes of a group of neurons span a subspace of the 20d image space comprised of all linear combinations of the population’s preferred axes. We can thus compare LFP tuning to a population of single neurons by measuring the smallest angle between the LFP’s preferred axis and any direction in this subspace (Fig. 3A, see Methods 6.5.8, 6.5.9). Precisely, this is the angle between the LFP’s preferred axis and the most similar axis inside of the subspace spanned by the neurons, which falls in the range of [0^◦^, 90^◦^]. A small angle indicates that the LFP’s preferred axis is well approximated by a linear combination of the neurons’ preferred axes; an angle of 90^◦^ indicates that the LFP’s preferred axis cannot be predicted by any combination of the neurons’ preferred axes.

We quantified the relationship between population tuning homogeneity and LFP-neuron similarity by measuring the angle between each LFP axis and the subspaces comprised of the preferred axes of simultaneously recorded neurons on the same channel (*n* = 130 channels with ≥ 2 axis tuned neurons and axis tuned LFP). Within-channel tuning homogeneity and the similarity between LFP axes and the subspace defined by the axes of local single-neuron populations were positively correlated (Fig. 3C, linear mixed effects model with electrode as random effect, main effect *β* = 0.178, CI=[0.035, 0.322], Wald *z* = 2.44, *p* = 0.015; full specification in Methods 6.5.9). This finding indicates that the more homogeneous the single-neuron populations are, the more similar LFP tuning is to that of the neurons. In contrast, when tuning of the neurons was inhomogeneous, the direction of the LFP axes was not predictable from the tuning of the neurons.

We then sought to confirm these results were not an artifact of our image embedding procedure excluding relevant features. We performed an analogous experiment by directly measuring the similarity of neurons’ and channels’ response vectors. For this, we operationalized homogeneity of a channel as the absolute value of the mean pairwise Pearson correlations of neurons’ response vectors for all unique pairs of simultaneously recorded neurons (Methods 6.5.7). We then measured the similarity between LFP and a population of single neurons by using the cross-validated correlation between actual LFP during held-out trials and the predictions of a ridge regression model fit to predict LFP given the spike counts of all neurons simultaneously recorded on the same channel. We found the same results as reported above (Fig. 3D-E; linear mixed effects model with random intercept for electrode, main effect *β* = 0.340, CI=[0.156, 0.524] Wald *z* = 3.62, *p* = 3.00 × 10^−4^; full specification in Methods 6.5.9), confirming they are not an artifact of our choice of image space.

### 3.5 Adding off-subspace LFP channels improves decoding

If our interpretation of the preceding homogeneity results is correct, we should expect that we add the most novel information to a population of axes if we choose the additional axis based on how dissimilar it is from the existing population. This question has important implications for decoding or reconstructing visual information from small single-neuron populations. We thus constructed a decoding experiment with sampled pseudopopulations to test whether the addition of off-subspace LFP channels improves stimulus decoding. This provides a proxy for whether off-subspace channels contribute new information not previously accounted for by the population.

After pooling all axis tuned neurons (n=666), we randomly sampled 1000 “base” pseudopopulations for population sizes of {20, 40, 60, 80} neurons. We then estimated the subspace spanned by the axes of the pseudopopulation and the dimensionality thereof (see Methods 6.5.8 for subspace and dimensionality estimation). For each base pseudopopulation, we selected two populations of LFP channels after pooling all axis-tuned LFP channels (n=359). A base pseudopopulation’s “on-subspace” population consists of the 40 LFP channels whose axes had angles to the pseudopopulation subspace closest to 0^◦^–that is, the LFP axes most similar to the pseudopopulation. Similarly, the “off-subspace” pseudopopulation of LFP channels for a given subspace consists of the 40 LFP channels whose axes had the angle to the single-neuron pseudopopulation subspace closest to 90^◦^. When we performed this sampling, we confirmed that the off-subspace populations indeed had significantly larger angles to their base pseudopopulations than on-subspace populations as we should expect by construction (Fig. 3F). Results for LFP populations of {20, 40, 60} are consistent with those reported below.

We next combined each base pseudopopulation and its respective on-subspace pseudopopulation to produce the set of on-subspace augmented pseudopopulations. We did the same with each base population and its respective off-subspace pseudopopulation to produce the set of off-subspace pseudopopulations. We confirmed that off-subspace augmented pseudopopulations spanned a significantly higher number of stimulus space dimensions than either base or on-subspace augmented populations, as should be expected by construction. This indicated that the off-subspace populations added additional information about the stimulus space beyond the base or on-subspace augmented pseudopopulations (Fig. 3G). We note that this effect is much more pronounced at low base population counts (20-40 neurons) and disappears by a base population size of 80 because populations of this size almost always span all of the 20D image space already.

We reasoned that additional coverage of image space provided by off-subspace channels was the main driver for improved image reconstruction. To confirm this, we attempted to reconstruct images using our base and augmented pseudopopulations. For each pseudopopulation (base, on-subspace augmented, or off-subspace augmented), we fit a ridge regression model to predict stimulus features from the population responses (see Methods 6.5.10). If the dimensionality of the population is in fact the driver of reconstruction performance, we should expect that the base and on-subspace populations’ reconstruction performance increases with base population dimensionality, while the off-subspace augmented populations should show reconstruction performance near ceiling regardless of the base dimensionality. Further, these decoding performances should converge at a base population dimensionality of 20, as no novel information can be added. This is precisely what we found (Fig. 3H), indicating that augmenting pseudopopulations with off-subspace LFP channels is a promising method for improving reconstruction accuracy in regimes with scarce single-neuron data.

### 3.6 Local fMRI response predicts coarse but not fine trends in single-neuron tuning

Finally, we sought to characterize the relationship between single unit responses and the fMRI response surrounding an electrode. Upon visual inspection, we found that several of our electrodes fell within a face patch (as identified using a univariate contrast of faces with all other categories). Populations recorded from these electrodes were, as has previously been reported, strongly responsive to faces relative to other categories as evidenced by high FSI scores (Fig. 4A) [46–49]. However, many of our electrodes fell outside of traditionally defined face patches and in regions with significantly lower fMRI response to faces than other categories (Fig. 4B). While the majority of the neurons on these electrodes preferred non-face categories, we still found collections of face-selective neurons outside of face patches. In order to better understand the relationship between fMRI response and single neuron tuning, we quantified category-level tuning of the fMRI activity in the vicinity of the electrodes and the paired single-neuron populations recorded on the same electrodes.

**Figure 4:**
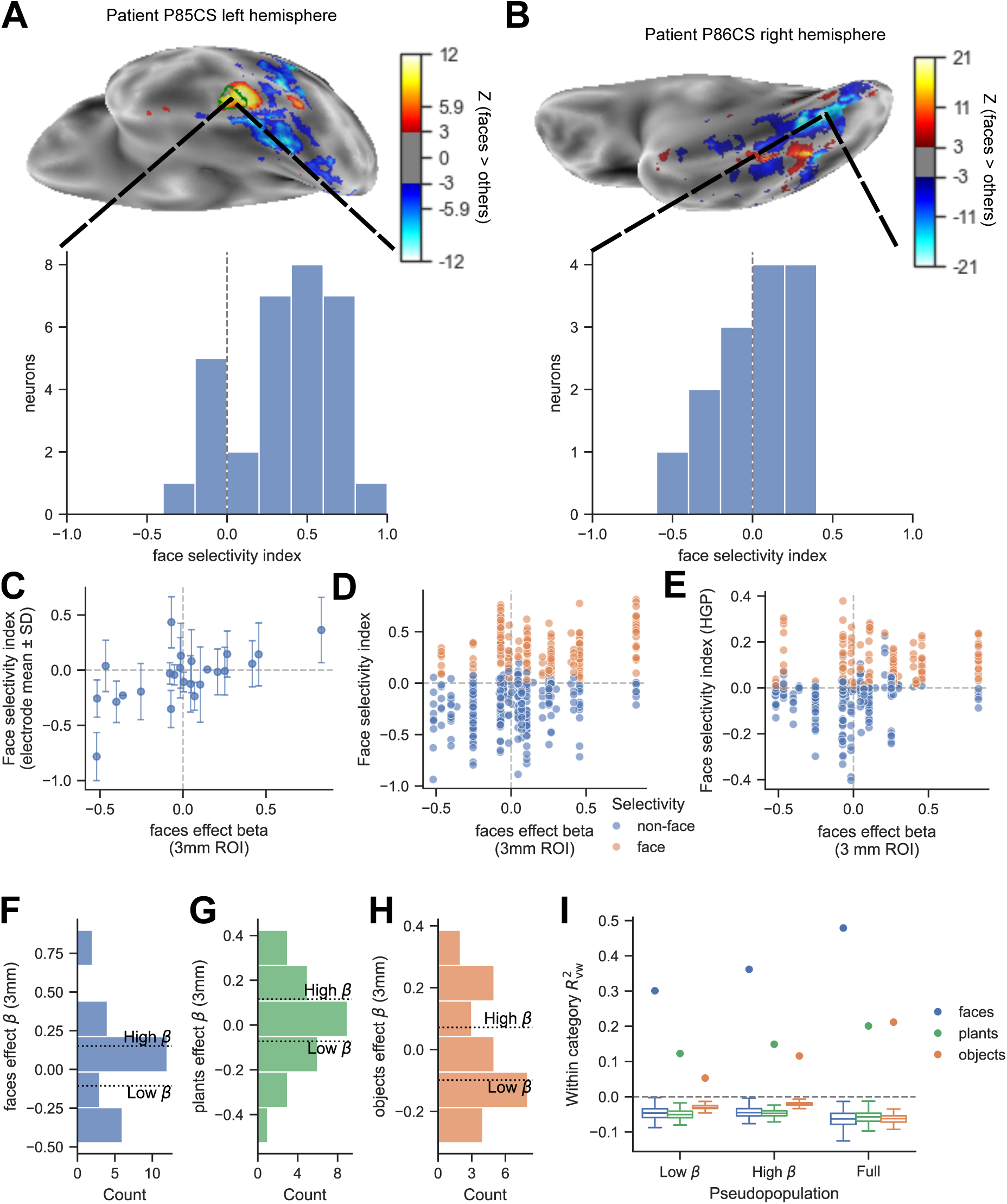
Global, but not local, agreement between single-unit and BOLD responses (A-B) Inflated ventral surface of fsnative mesh. The overlaid parametric statistical map shows the z-score vertices with *z* ≥ 3 for the faces *>* others contrast and tSNR ≥ 40. The attached histogram shows the electrode implant location and the distribution of face selectivity indices (FSI) of the population of neurons recorded on the electrode. **(A)** shows the left hemisphere from P85CS. This electrode was localized within a canonical “face patch” region based on BOLD activity. Almost all (25/31) units identified on this electrode show a preference for faces relative to other categories, with the majority of these showing a strong preference for face images, consistent with prior reports of neurons in face patches. **(B)** shows the right hemisphere from P86CS. This electrode was localized within a region with significant BOLD response to non-face objects, yet we observe a set of cells with strong face-selective responses. **(C)** Scatter plot showing the average FSI of all neurons recorded on an electrode and the BOLD response to face images recorded within 3mm of the electrode. Error bars show 1 standard deviation. The relationship between mean FSI and local BOLD activity is significant (*n* = 27 electrodes using OLS with wild cluster bootstrap within *c*= 15 patients, *β* = 0.48, *t* = 3.45, *p* = 0.008). **(D)** Scatter plot showing each neuron’s FSI and BOLD response to face images from the vertices within 3mm of its accompanying electrode. Orange denotes neurons for which faces was the category with maximum response. Face selectivity of cells recorded from an electrode, as well as the proportion of face-preferring cells, increases with BOLD effect in the region surrounding the electrode. However, multiple electrodes with lower BOLD responses to faces than other categories show populations of face-preferring neurons. **(E)** Same as **D** with points representing channels instead of neurons. The relationship between FSI and BOLD activity at the electrode level is significantly positive (*n* = 27 electrodes using OLS with wild cluster bootstrap within *c* = 15 patients, *β* = 0.117, *t* = 5.19, *p* = 0.0008), but we observed comparatively fewer examples of channels displaying high face selectivity in regions with preferences for categories other than faces or channels displaying preference for non-face categories in regions with strong BOLD preference for faces. **(F-H)** Histograms showing distribution of category-specific BOLD activity averaged within 3mm of each electrode. Low *β* and High *β* markers show 30th and 70th percentile cutoffs used to select pseudopopulations for within-category decoding. **(I)** Variance-weighted *R*^2^ when reconstructing images within-category using 10-fold cross-validation. Low *β*, High *β*, and Full pseudopopulations were constructed per category by grouping all neurons drawn from electrodes with category-specific BOLD below the 30th percentile, above the 70th percentile, or with no selection criteria, respectively. Boxplots show 95% CI of the null distribution from a permutation test. While within-category reconstruction is better in the High *β* group than Low *β* group across categories, populations drawn from Low *β* regions show consistently significant within-category reconstruction performance.

The fMRI response around a given electrode was quantified by computing a category preference for each vertex in VTC. Electrodes were first localized by registering the postoperative CT scan to the patient’s T1w anatomical scan to find the native location of the electrode (Fig S6A,D). At each vertex, we defined a category’s preference *β̃_c_* as its GLM *β* minus the mean *β* across faces, plants, and objects (Methods 6.5.12). This provides a measure, in units of percent signal change, of how strongly a vertex preferred each category relative to the average across categories. *β̃_c_* values were then computed per electrode by intersecting the FreeSurfer native mesh with a spherical radius surrounding the electrode’s location to capture uncertainty about the final location of any given microwire (Fig S6B,E). For each category, the *β̃_c_* scores of all vertices within the sphere were averaged to yield a preference score for that electrode (Methods 6.5.12, Fig S6C,F). Figure 4F-H show the per-category distributions of normalized *β* values.

For the corresponding single-unit responses, we quantified category selectivity with a selectivity index (*SI_c_*): the difference between category *c*’s mean response and the mean response between all other categories, divided by their sum (Methods 6.5.2). Positive values indicate a stronger response to that category, and 0.33 corresponds to a response twice as large as others. For faces, this is equivalent to the face selectivity index (FSI) used in prior work.

We first analyzed the relationship between mean face selectivity index (*SI_face_*) of the population of single neurons recorded on a channel and the normalized fMRI response to faces surrounding that channel. We found a significant positive relationship between these values (*n* = 27 electrodes using OLS with wild cluster bootstrap within *c* = 15 patients, *β* = 0.48, *t* = 3.45, *p* = 0.008, Fig. 4C). Looking more closely at the face preferences of individual neurons extracted from these electrodes (Fig. 4D), though, we found that the pattern we observed in Fig. 4B recurs across electrodes: face-selective cells often appear in regions of cortex with fMRI preferences for other categories. We performed a similar examination of the relationship between *SI_face_* computed for channels using the LFP response (Fig. 4E). At the electrode level, we also see a significant positive relationship between average *SI_face_* of the channels on an electrode and the fMRI response to faces surrounding the electrode (*n* = 27 electrodes using OLS with wild cluster bootstrap within *c* = 15 patients, *β* = 0.117, *t* = 5.19, *p* = 0.0008). A definitive comparison of the relative strengths of these relationships would be difficult given the small sample size, but we observed comparatively fewer examples of channels displaying high face selectivity in regions with preferences for categories other than faces or channels displaying preference for non-face categories in regions with strong fMRI responses for faces.

We next asked whether the category-preferring cells we found from single-unit recordings that are located outside of their respective category patches carry sufficient information to support within-category reconstruction of stimuli. To test this, we first constructed High *β* and Low *β* pseudopopulations for each category by pooling neurons from the electrodes with normalized fMRI preferences above the 70th and below the 30th percentile, respectively, for each category (see Fig. 4F-H for distributions of fMRI preference). In total, we performed decoding with 9 pseudopopulations: one Low *β*, one High *β*, and one Full pseudopopulation that pooled all neurons recorded for each of our face, plant, and object categories. For each pseudopopulation, we performed 10-fold cross-validated reconstruction of the images within its respective category (Fig. 4I). For all categories examined, we found that within-category reconstruction using the Low *β* pseudopopulation is less accurate than when using the High *β* pseudopopulation, though still statistically significant and practically comparable. This suggests that pseudopopulations of neurons pulled from outside of category-preferring fMRI regions carry information comparable to pseudopopulations pulled from within category-selective regions, and thus that the information necessary for within-category discrimination of stimuli is more distributed throughout the ventral temporal cortex than fMRI would suggest. We confirmed that this reconstruction performance holds across image-space dimensions (Fig S7). Furthermore, we found significant within-category decoding using pseudopopulations assembled from single electrodes in Low *β* regions as well (Fig S8), confirming that this is a phenomenon of local populations as well as global ones.

## 4 Discussion

Invasive recordings from the human brain are exceedingly rare, and as such most investigations rely on coarser measures by necessity. How much of the underlying single neuron activity is captured by such measures is of great interest as a result. In this study we leverage a large dataset of single neuron, LFP, and fMRI activity that we acquired in the well-studied domain of visual object perception to answer these long standing questions. We find that LFPs encoded object features similarly to simultaneously recorded neurons (on the same wire) only when each of the neurons in that population shared a similar object encoding axis (referred to as homogeneity in the text). We further found that the category-selective fMRI response was a significant predictor of both single-unit and high-gamma-LFP object selectivity. However, in addition to these broad correspondences between aggregate measures of population response and the single neurons underlying them, we also found inconsistencies. First, inhomogeneous populations of neurons are poorly characterized by LFP. Second, single-neuron and LFP responses outside category-tuned regions identified by fMRI carried comparable amounts of information about stimuli to those within fMRI-defined category-tuned regions. To our knowledge, the dataset we present represents the largest dataset of BOLD, LFP, and single-unit data collected in humans [50].

We find axis tuning of high gamma (70-170Hz) LFP activity. We further confirm that this response is linear rather than nonlinear (Fig. 2E-G) and that an inverse mapping preserves variance necessary to reconstruct stimuli (Fig 2H-J). These findings are consistent with previous work demonstrating that object features predict both responses of the neurons hypothesized to drive the high gamma response [2, 3] and predict signals from macroelectrodes in human VTC [51, 52]. We further find that the similarity of the two modalities’ responses is well predicted by the homogeneity of the underlying single-neuron population (Fig. 3 A to E). The lack of correspondence in inhomogeneous regions of cortex highlights that the high gamma signal cannot always be interpreted as a faithful proxy of the neurons surrounding the recording site [14, 53]. This stems from our inability to discern homogeneous from inhomogeneous regions on the basis of LFP alone, leaving no method to distinguish channels that are more or less likely to encode similar information to surrounding neurons. While it may not always faithfully reflect local single-neuron populations, LFP signal carries meaningful information about the stimulus space and provides measurable benefit for decoding in a practical context (Fig. 3F-H). Thus, LFPs provide a valuable tool for improving decoding or other population-based measures in cases with limited available data (e.g. single-session decoding of imagined images, [43]).

Turning to our fMRI data, we sought to understand the degree to which the fMRI response aligned with populations of single neurons, and whether there was significance to instances of disagreement. We found significantly more face-selective neurons on electrodes close to face-selective fMRI response, consistent with prior work (Fig. 4A, C-D) [22, 38, 46–49, 54]. More generally, we found that this was true across categories (not shown). As has been noted previously, the presence or absence of an fMRI signal is not always reflective of information carried by single-unit spiking [20, 37, 55]. Indeed, we reliably observed neurons selective for a category at sites with stronger univariate fMRI response to other categories (Fig. 4B, D), indicating that information relevant to a category is present outside the regions identified by fMRI. Moreover, decoding experiments indicated that these populations of neurons located well outside the area identified by fMRI carry significant information distinguishing between members of a category, with accuracies comparable to populations of neurons drawn from regions with a strong fMRI preference for that category (Fig. 4I).

Our results highlight a dissociation between category tuning and representational content, showing that within human VTC, univariate fMRI selectivity around an electrode predicts aggregate tuning, but does not indicate where within-category information is available. Category patches have been noted to contain a high density of neurons with similar preferred features [41, 42, 56, 57], but the dimensions of image space necessary to separate specific exemplars are shared between categories [58]. The repeated occurrence of visual features across category patches, then, would seem to follow naturally from the assembly of millimeter-scale category-selective patches from populations of feature-tuned single neurons. In an idealized case, a neuron tuned to a round shape might be equally useful for distinguishing between round and square faces or between clocks and toasters. The presence of multiple such neurons tuned to different dimensions would be sufficient to facilitate reconstruction within a category, even in the absence of sufficient collective activity to appear as a preference for that category based on the fMRI response. Such an organization would be consistent with coactivation of putative cortical columns in macaque IT cortex by stimuli of disparate categories [56, 59].

In this current study we directly compared single neuron and high-gamma power modulation by individual object features and separately compared category-level responses of both single neurons and high-gamma to fMRI BOLD. The block design of the localizer precluded a direct modeling of BOLD as a function of individual stimulus features, which would provide a direct comparison mechanism and hence stronger conclusions. Future work will be required to collect more data within-patients and determine if individual variations of the type long reported in fMRI literature [60] exist in single neuron and high gamma responses. Finally, it is also unclear if these results will hold in individuals who have conditions affecting their visual object recognition like congenital prosopagnosia.

Our findings highlight both the promise and the limitation of using population-level measurements to study the human brain. fMRI and LFP provide essential access to neural representations at scales that are otherwise impossible to sample, and our results show that both measures capture meaningful information about object selectivity in VTC. However, the relationship between these signals and single-neuron tuning depends on the functional organization of the local single-neuron population and on the representational scale being measured. The correspondence we observe across modalities suggests that common representational structure is preserved across these scales, but the failures of correspondence are equally informative. In particular, the dependence of LFP-neuron alignment on local homogeneity indicates that aggregate signals may obscure important heterogeneity in the underlying single-neuron population and limit the certainty that LFP can offer when asking questions about local single-neuron tuning. Our results indicate that coarser measures of brain activity do not capture the full picture when the underlying neurons are inhomogeneous. As such, a focus on the level of individual neurons will be critical to understanding and is ultimately required produce a unified account of object representation in the human brain.

## 5 Acknowledgments

We thank the staff of the epilepsy monitoring unit (neuromonitoring staff, nursing staff, and physicians) and of the Biomedical Imaging Research Institute at Cedars-Sinai Medical Center for patient care and support. We thank the staff of the Research Imaging Core at the Cedars-Sinai Health Sciences University for assistance with protocol development and acquisition of imaging data. We thank members of the Rutishauser and Adolphs labs—namely, J.M. Tyszka—for helpful comments throughout all stages of this project. We thank the patients for all of their patience and perseverance.

### 5.1 Funding

This work was funded by the BRAIN initiative through the NIH Office of the Director (U01NS117839 to U.R.), NIMH (R01MH134990 to U.R., and R.A.), the JST Moonshot R&D Program (Japan Grant Number JPMJMS2294 to R.A.), and the Simons Foundation Collaboration on the Global Brain (U.R. and R.A.). A.V.B. was supported by the Howard Hughes Medical Institute through the Gilliam Fellows Program.

### 5.2 Author contributions

A.V.B, V.S.W., U.R., and R.A. designed the study. V.S.W. and A.V.B. collected and analyzed the data. A.V.B., V.S.W., U.R., and R.A. wrote the paper, with input from C.M.R, J.M.C., D.J.B, and A.N.M.; C.M.R., J.M.C., and L.M.B. provided patient care and facilitated experiments. A.N.M. and D.J.B. performed surgery.

## 6 Methods

### 6.0.1 LLM disclosure

Both Claude Code and Cursor coding agents were used for the development of analysis code for this manuscript. All outputs were reviewed by A.V.B. or V.S.W.

### 6.1 Participants

The study participants were 27 adult patients who were implanted with depth electrodes for seizure monitoring as part of an evaluation for treatment of drug-resistant epilepsy. All patients provided informed consent and volunteered to participate in this study (Study 572). 16 of the 27 patients additionally consented to and completed a pre-operative fMRI session. Research protocols were approved by the institutional review board of Cedars-Sinai Medical Center (Study 41693). Electrophysiology tasks were conducted while patients stayed in the epilepsy monitoring unit following implantation of depth electrodes. Preoperative fMRI was completed 1-4 weeks before depth electrode implantation. The location of the implanted electrodes was determined by clinical needs. The single-neuron results were analyzed across all 27 patients. Each of the 27 patients included in this study had at least one depth electrode targeting the ventral temporal cortex. Of the data we include, a subset of 456 visually responsive neurons (367 axis tuned) drawn from 57 sessions across 17 patients were previously reported in [43].

### 6.2 Stimuli and tasks

Psychophysical tasks are reported as described in [43].

#### 6.2.1 Localizer

This task was adapted from the task used in [46]. Patients viewed 96 (grayscale stimuli, gray background) drawn evenly from face, object, plant, hand, body, and scrambled categories. Stimuli were presented in blocks of 16 images from the same category. For each block lasting 16s, stimuli were randomly drawn from a single category and presented at a rate of 2Hz with 12.5% designated as 1-back probes. Responses were recorded using NordicNeuroLabs repsonse grips (https://services.gehealthcare.com/gehcstorefront/p/E8825AE). The experiment contained 8 blocks of face images and two of all other categories, for a total of 16 stimulus blocks. Stimulus blocks were separated by blocks of scrambled images, totaling 32 blocks per run. Patients each completed 2-3 runs of the localizer.

#### 6.2.2 Screening

Patients viewed 500 object stimuli (grayscale, white background, size: 224×224) with varying features (taken from www.freepngs.com) 4 times each for a total of 2000 trials in a shuffled order. Equal numbers of images were drawn from “face”, “text”, “animal”, “object”, and “plant” categories. Images were displayed on a laptop computer with a 15.5” screen placed 1 meter away and subtended 6-7 visual degrees. Each image remained on screen for 250 ms, followed by an inter-trial interval consisting of a blank screen shown for 100-150 ms (randomized). The task was punctuated with yes/no ‘catch’ questions pertaining to the image that came right before the question, requiring the patients to pay close attention in order to answer them correctly. Catch questions occurred randomly between 2 and 80 trials after the previous one. Patients responded to the questions using an RB-844 response pad (https://cedrus.com/rb_series/). Trials following catch questions were not excluded.

### 6.3 fMRI

#### 6.3.1 Image collection

Imaging was performed on a Siemens MAGNETOM Vida 3T MRI scanner at Cedars-Sinai Medical Center. Each patient completed a single scanning session. Structural MRI consisted of one T1-weighted image acquired using a 3D SPACE (turbo spin-echo) sequence (sagittal, 176 slices, 1 mm isotropic resolution, TE = 11 ms, TR = 700 ms, flip angle = 120°, compressed sensing factor = 4). One T2-weighted image was acquired using a 3D SPACE sequence (sagittal, 192 slices, 1 mm isotropic resolution, TE = 408 ms, TR = 3200 ms, flip angle = 120°, compressed sensing factor = 4).

Each patient then underwent functional MRI scanning during performance of a face localizer task (3 runs, ∼ 9.4 min per run, ∼ 28 min total). All functional imaging was performed using a gradient-echo EPI sequence with simultaneous multi-slice acceleration and Siemens online prospective motion correction (MoCo; TR = 826 ms, TE = 31 ms, flip angle = 52°, voxel size = 2.4 mm isotropic, 60 slices, multiband acceleration factor = 6). In each session, a spin-echo EPI field map was acquired in both anterior-to-posterior and posterior-to-anterior phase-encoding directions with prescription matching that of the functional images for use in geometric distortion correction.

#### 6.3.2 Exclusions

Select runs from several patients were excluded because they experienced interruptions during data collection or the collected data did not meet quality control thresholds. Patients P114CS and P115CS both experienced technical difficulties during scanning and only completed 2 of 3 localizer runs. Poor BOLD-T1w registration during preprocessing led to exclusion of runs from P82CS (run 1), P85CS (runs 1 and 2), and P114CS (runs 1 and 2). Since all of P114CS’s data were excluded during quality control, this patient was dropped from further fMRI analyses.

P73CS and P90CS were scanned, but P73 lacked broadband LFP (only a high-pass filtered version at 300hz was saved) and no VTC neurons were isolated during the Screening task for P90CS. Their fMRI data were excluded from further analysis.

#### 6.3.3 Preprocessing

Results included in this manuscript come from preprocessing performed using *fMRIPrep* 25.2.5 (Esteban et al. [61]; Esteban et al. [62]; RRID:SCR_016216), which is based on *Nipype* 1.10.0 (Gorgolewski et al. [63]; Gorgolewski et al. [64]; RRID:SCR_002502).

The below text was initially generated by *fMRIPrep* using the provided boilerplate and subsequently modified to detail the deviations necessary for our clinical data. Specifically, 6.3.4 and 6.3.4 appear as generated by *fMRIPrep*. 6.3.4 contains a *Reference T1-weighted image* section generated by *fMRIPrep* but is otherwise a description of our own method.

#### 6.3.4 Anatomical data preprocessing

Structural images were preprocessed using a combination of FreeSurfer 8.2.0 and fMRIPrep 25.2.5. Owing to the clinical nature of early data collection, our patients were scanned with T1-weighted SPACE acquisitions. The available gray-white intensity contrast is a poor match the assumptions made by the segmentation models available within fMRIPrep and FreeSurfer’s recon-all pipeline. We instead performed tissue segmentation, surface reconstruction, and partial volume estimation using recon-all-clinical, FreeSurfer’s clinical reconstruction stream which performs tissue segmentation and surface reconstruction in a manner robust to intensity contrast [65]. These derivatives are then placed into the fMRIPrep anatomical reference space and provided to fMRIPrep for the remaining preprocessing. A diagram of the preprocessing pipeline is available in Fig S1.

##### Reference T1-weighted image

A total of 1 T1-weighted (T1w) image was collected for each patient. The T1w image was corrected for intensity non-uniformity (INU) with N4BiasFieldCorrection [66], distributed with ANTs 2.6.2 [67, RRID:SCR_004757], and used as T1w-reference throughout the workflow. The T1w-reference was then skull-stripped with a *Nipype* implementation of the antsBrainExtraction.sh workflow (from ANTs), using OASIS30ANTs as target template.

##### Cortical reconstruction

Reconstruction was run per participant using FreeSurfer’s clinical reconstruction pipeline, recon-all-clinical.sh. SynthSeg was used to obtain volumetric tissue segmentations and linear registration to Talairach space [68], SynthSR was used to produce a synthetic 1mm isotropic MPRAGE scan [69], and SynthDist was used to produce isotropic signed-distance functions of the white and pial surfaces [70]. FreeSurfer tessellated those maps, corrected topology, fit the white and pial surfaces, registered each hemisphere to the fsaverage sphere, and wrote the standard cortical parcellation. The surfaces lie on the clinical reconstruction grid. mri/T1.mgz was pointed at the SynthSR-generated volume. mri/orig.mgz was pointed at norm.mgz, the volume in which the surfaces were placed.

##### Tissue fractions

Partial volume estimates of cortical gray-matter, subcortical gray-matter, white-matter and cerebrospinal fluid were computed using FreeSurfer’s mri_compute_volume_fractions provided with the segmentation (aseg.mgz) as well as white and pial surfaces computed using recon-all-clinical. The combined gray-matter map is the sum of the cortical and subcortical gray-matter maps.

##### Registration to fMRIPrep reference

The SynthSR generated T1.mgz was registered to the inhomogeneity-corrected T1w image (desc-preproc_T1w) using the linear scanner-RAS map provided by the image headers (lta_convert --regheader, type LINEAR_RAS_TO_RAS). This was chosen because the two images share scanner coordinates, and was validated by visual inspection of each patient’s registration. The forward and inverse map of this transformation were saved as ITK transforms and used for FreeSurfer-to-T1w alignment. They are also provided to the later fMRIPrep run as precomputed anatomical derivatives (from-fsnative_to-T1w and from-T1w_to-fsnative). The gray-matter, white-matter, and cerebrospinal fluid fractions were resampled onto the grid and affine of the fMRIPrep reference T1w image (desc-preproc_T1w) using the same header transformation (mri_vol2vol --regheader) and trilinear interpolation. Reconstructed surfaces were left in the reconstruction space as expected by fMRIPrep when provided with forward and inverse maps between FreeSurfer and T1w space.

##### Use by fMRIPrep

After registration of the recon-all-clinical and mri_compute_volume_frations outputs to the T1w reference space, the inhomogeneity-corrected T1w image, brain mask (produced by fMRIPrep), tissue fractions, discrete segmentation, header transforms, and clinical surfaces were assembled in a BIDS-compliant anatomical derivatives folder. fMRIPrep was then run again using the --fs-no-resume flag and with the previously mentioned anatomical derivatives supplied.

##### Preprocessing of *B*_0_ inhomogeneity mappings

A total of 1 fieldmap was found available within the input BIDS structure for this particular patient. A *B0*-nonuniformity map (or *fieldmap*) was estimated based on two (or more) echo-planar imaging (EPI) references with topup (Andersson et al. [71]; FSL None).

##### Functional data preprocessing

For each of the 3 BOLD runs found per patient (across all tasks and sessions), the following preprocessing was performed. First, a reference volume was generated, using a custom methodology of *fMRIPrep*, for use in head motion correction. Head-motion parameters with respect to the BOLD reference (transformation matrices, and six corresponding rotation and translation parameters) are estimated before any spatiotemporal filtering using mcflirt [FSL, 72]. The estimated *fieldmap* was then aligned with rigid-registration to the target EPI (echo-planar imaging) reference run. The field coefficients were mapped on to the reference EPI using the transform. The BOLD reference was then co-registered to the T1w reference using bbregister (FreeSurfer) which implements boundary-based registration [73]. Co-registration was configured with six degrees of freedom. The aligned T2w image was used for initial co-registration. BOLD runs were slice-time corrected to 0.362s (0.5 of slice acquisition range 0s-0.725s) using 3dTshift from AFNI [74, RRID:SCR_005927]. Several confounding time-series were calculated based on the *preprocessed BOLD*: framewise displacement (FD), DVARS and three region-wise global signals. FD was computed using two formulations following Power (absolute sum of relative motions, Power et al. [75]) and Jenkinson (relative root mean square displacement between affines, Jenkinson et al. [72]). FD and DVARS are calculated for each functional run, both using their implementations in *Nipype* [following the definitions by 75]. The three global signals are extracted within the CSF, the WM, and the whole-brain masks. Additionally, a set of physiological regressors were extracted to allow for component-based noise correction [*CompCor*, 76]. Principal components are estimated after high-pass filtering the *preprocessed BOLD* time-series (using a discrete cosine filter with 128s cut-off) for the two *CompCor* variants: temporal (tCompCor) and anatomical (aCompCor). tCompCor components are then calculated from the top 2% variable voxels within the brain mask. For aCompCor, three probabilistic masks (CSF, WM and combined CSF+WM) are generated in anatomical space. The implementation differs from that of Behzadi et al. in that instead of eroding the masks by 2 pixels on BOLD space, a mask of pixels that likely contain a volume fraction of GM is subtracted from the aCompCor masks. This mask is obtained by dilating a GM mask extracted from the FreeSurfer’s *aseg* segmentation, and it ensures components are not extracted from voxels containing a minimal fraction of GM. Finally, these masks are resampled into BOLD space and binarized by thresholding at 0.99 (as in the original implementation). Components are also calculated separately within the WM and CSF masks. For each CompCor decomposition, the *k* components with the largest singular values are retained, such that the retained components’ time series are sufficient to explain 50 percent of variance across the nuisance mask (CSF, WM, combined, or temporal). The remaining components are dropped from consideration. The head-motion estimates calculated in the correction step were also placed within the corresponding confounds file. The confound time series derived from head motion estimates and global signals were expanded with the inclusion of temporal derivatives and quadratic terms for each [77]. Frames that exceeded a threshold of 0.5 mm FD or 1.5 standardized DVARS were annotated as motion outliers. Additional nuisance timeseries are calculated by means of principal components analysis of the signal found within a thin band (*crown*) of voxels around the edge of the brain, as proposed by [78]. The BOLD time-series were resampled onto the following surfaces (FreeSurfer reconstruction nomenclature): *fsnative*, *fsaverage5*. All resamplings can be performed with *a single interpolation step* by composing all the pertinent transformations (i.e. head-motion transform matrices, susceptibility distortion correction when available, and co-registrations to anatomical and output spaces). Gridded (volumetric) resamplings were performed using nitransforms, configured with cubic B-spline interpolation. Non-gridded (surface) resamplings were performed using mri_vol2surf (FreeSurfer).

Many internal operations of *fMRIPrep* use *Nilearn* 0.11.1 [79, RRID:SCR_001362], mostly within the functional processing workflow. For more details of the pipeline, see the section corresponding to workflows in *fMRIPrep*’s documentation.

### 6.4 Electrophysiology

The data in this paper was recorded from left and/or right VTC using Behnke-Fried micro-macro electrodes (Ad-Tech Medical Instrument Corporation) [80]. All analyses in this paper are based on the signals recorded from the 8 microwires protruding from the end of each VTC electrode. Recordings were performed with an FDA-approved electrophysiology system, and sampled at 32khz (ATLAS, Neuralynx Inc.).

#### 6.4.1 Spike sorting and quality metrics

Signals were bandpass filtered offline in the range of 300-3000hz with a zero phase lag filter before spike detection. Spike detection and sorting were carried out via the semiautomated template matching algorithm Osort [81]. The properties of clusters identified as putative neurons and subsequently used for analysis were documented using a suite of spike quality metrics.

#### 6.4.2 LFP preprocessing

Only microwire channels in VTC on which at least one neuron had been isolated by spike sorting were analyzed. Sessions that had filtered broadband signals were excluded from the dataset. Raw continuous LFP data were read from Neuralynx .ncs files on a per-microwire, per-trial basis. Data were rescaled from digitized units to microvolts using the ADBitVolts conversion factor stored in the file header. Prior to analyzing LFPs, action potentials were removed and trials with interictal discharges and high-amplitude noise were excluded. First, to avoid leakage of spiking activity into lower frequency ranges **(citations)** the waveforms of detected spikes from the raw signal were removed by linearly interpolating the raw data from -1 to 2ms around each spike onset in the raw recording before downsampling to 1000 Hz using the MATLAB function *resample*. 60 Hz line noise and its harmonics were then removed using zero phase-lag band-stop filters **(Kovach citation)**.

We rejected trials contaminated by artifacts separately for each channel, using the raw voltage before computing spectral power. Each trial’s trace was then mean-centered, and three features were computed from it: the peak-to-peak amplitude, standard deviation, and largest absolute difference between consecutive samples (1ms apart). Together these features capture slow shifts and steps in the baseline (peak-to-peak), broadband bursts of high amplitude (standard deviation), and abrupt discontinuities (sample-to-sample difference). Each feature was converted to a robust z-score across all trials recorded on that channel in that session:

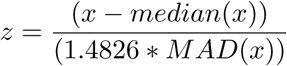

where MAD is the median absolute deviation. The factor 1.4826 makes the MAD equal to the standard deviation for normally distributed data. A trial was rejected on a channel if any z *>* 6, in a one-sided test so quiet trials were not rejected. If a feature’s MAD was zero on a channel, that feature was not used for that channel. Rejection was done independently for each channel, so a trial rejected on one channel could still be kept on others. Across 74 sessions and 675 channels, 2.2% of channel-trials were excluded.

#### Per-image band power

For each image presentation, we extracted an analysis window from 50 ms to 300 ms after image onset (250 ms per trial). For each channel, the trial-wise power spectra across all repetitions of each image were extracted, giving one mean spectrum for each of the 500 images. We defined high-gamma power for each image as the mean power across all frequency bins strictly between 70 and 170 Hz, on a linear scale. This gave a 500-image × channel matrix of high-gamma responses for each session. We saved these per-image band-power matrices, together with the channel identities and session information, for later axis-tuning analysis.

#### 6.4.3 Electrode localization

Electrode localization was based on postoperative computed tomography (CT) scans registered to the patients’ reference T1w MRI. Before automated registration, we initialized each patient’s CT scan by aligning their CT to T1w image manually before clipping pixel values to a minimum of -200. We then co-registered postoperative CT to T1w images using ANTs registration with the Mattes objective. Pixel values greater than 2000 (1800 for P97CS) were masked during registration to minimize the effect of metal implants on the registration process. We performed both rigid transforms for all images. Post-registration alignment of CT and T1w images was confirmed visually.

For P73CS, registration was performed using a postoperative T1w MRI scan instead of a CT. The same procedure was followed, except that no values were clipped or masked prior to registration.

The coordinates of the microwires from a given electrode shank were marked in native space as one location as individual microwire location cannot be discerned after implant.

### 6.5 Analysis

#### 6.5.1 Response vector computation

All analyses are based on the spike count of a given neuron or average HGP of a given channel to a given image. In the screening task, the response of a neuron to an individual image was computed by averaging spikes in a 250 ms long window that begins at the time of the neuron’s response latency. HGP was averaged 50-300ms after image onset. Responses were then averaged across repetitions of the same stimulus identity to produce a 500 dimensional response vector per neuron or recording contact.

#### 6.5.2 Selectivity index computation

For single unit responses, selectivity was characterized by a category-general selectivity index similar to prior work ([41]). For a given category, *c*, with response *r̄_c_*, the selectivity index of the category is:

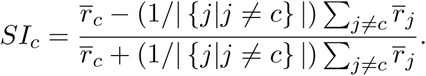

Using this scale, positive values indicate that the response to category *c* was greater than the average of other categories. A value of 0.33 indicates that the response was twice as large as the other categories.

#### 6.5.3 Object feature extraction

We built a high dimensional object space by feeding our 500 stimulus images into the pre-trained MATLAB implementation of AlexNet (Deep Learning Toolbox, command: ‘net = alexnet’). The responses of the 4096 nodes in fc6 were extracted to form a 500 x 4096 matrix (using the ‘activations’ function). PCA was then performed on this matrix yielding 499 PCs, each of length 4096. To reduce the dimensionality of this space we retained only the first 20 PCs, which together captured 64.39% of the response variance across fc6 units. This layer and number were motivated by the observation that both single neuron and LFP responses were better predicted by 20 PCs than other choices of PC count across AlexNet layers (Fig. S2). PC dimensions beyond 20 were reconstructed relatively poorly, indicating population responses held relatively little information about them (Fig. S2C-F). The first two dimensions accounted for 20.17% of the response variance across fc6 units. For axis computation (see below), the matrix is normalized such that each dimension has unit length and identical variance.

#### 6.5.4 Axis tuning

##### Preferred Axis

Each neuron and LFP channel was modeled as a linear projection of image features. For a unit with per-image response vector *r* ∈ R and a visual stimulus parameterized by *x* ∈ R*^d^* (e.g., the first 20 PCs of image space), the axis model postulates

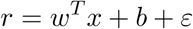

where the weight vector *w* ∈ R*^d^* is the unit’s preferred axis, and *b* is a scalar bias. This preferred axis captures the direction in image space that the neuron or LFP channel preferentially responds to. Unless otherwise noted, axes are fit using the spike triggered average technique described in Wadia et al. [43].

##### Principal Orthogonal Axis

The axis model further postulates that the cell does not respond to stimulus changes along directions orthogonal to its preferred axis. To test this, we define the principal orthogonal axis as the direction in image space capturing the maximum variance along directions orthogonal to *w*. That is, given *N* images with *d*-dimensional image features *X* ∈ R*^N^*^×*d*^, we find the remaining components of *X* after projecting out *w*:

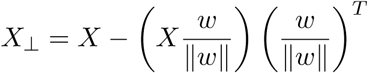

and compute the principal orthogonal axis as the first principal component of *X*_⊥_.

##### Significance and goodness of fit

Units whose response was significantly predicted by the projection of an image onto its preferred axis, but not by the projection onto its orthogonal axis, were classified as *axis-tuned*. Neuron responses were taken as mean-centered firing rates; LFP responses were taken as binned high-gamma power.

For the analyses below, we additionally fit per-unit Ridge regression axis models to obtain cross-validated *R*^2^ values quantifying each unit’s axis tuning quality. For each cell, the model is trained to predict the cell’s response to a given image (6.5.1) by using the corresponding image’s feature vector (6.5.3). Ridge regularization parameters were selected from a logarithmically spaced grid of 10 values between 10^−3^ and 10^3^ using RidgeCV with per-target alpha selection. Cross-validated *R*^2^ was computed by assembling held-out predictions across 10-fold splits and computing the coefficient of determination from the full out-of-sample prediction matrix.

#### 6.5.5 Testing the sufficiency of a single linear axis

##### Models

For each axis-tuned LFP channel we asked whether a linear ramp along a single preferred axis fully describes its tuning, or whether additional second-order structure in object space improves prediction of held-out responses. The multi-axis model added a general quadratic form,

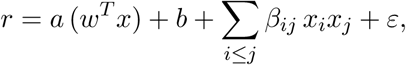

comprising all *d*(*d* + 1)*/*2 = 210 pairwise products of the features. Because these products span the square of the projection onto *w* as well as every other second-order term, the multi-axis model captures both curvature of the response along the preferred axis and tuning to directions other than the preferred axis, including interactions between directions.

##### Cross-validation

Models were compared using 10-fold cross-validation. *w*, *a* and *b* were estimated from the training images, and the coefficients *β_ij_* were obtained by ridge regression of the one-axis residuals on the pairwise products, each standardized using its training mean and standard deviation. The ridge penalty was selected separately in every training fold, from 20 logarithmically spaced values between 10^−2^ and 10^4^ times the number of training images together with an infinite penalty (which reduces the multi-axis model to the one-axis model), by minimizing the exact leave-one-out squared error on the training images. Held-out images therefore never influenced model selection. When predicting held-out images, projections onto *w* were clipped to the range observed in training. Cross-validated *R*^2^ was computed as the coefficient of determination of the held-out predictions assembled across folds, and the test statistic was the difference Δ*R*^2^ = *R*^2^_multi_ − *R*^2^_one_.

#### 6.5.6 Population decoding

We decoded image features (6.5.3) from population responses using Ridge regression with 10-fold cross-validation. Population response vectors were generated by concatenating response vectors (6.5.1) across all axis tuned cells or all axis tuned recording contacts depending on the modality being examined. Features and responses were mean centered and scaled to unit variance across trials (fit on training data only) before fitting. Centering and scaling was performed independently per object feature and per neuron or recording contact. Alpha is chosen by RidgeCV’s built-in efficient leave-one-out (GCV) on each training fold. The grid is np.logspace(-3, 3, 10). Held-out predictions were inverse-transformed to the original feature scale and assembled across folds in image order. Under the axis model, the population response is *r* = *Wx* + *w*_0_, where *W* ∈ R*^n^*^×20^ stacks the channels’ preferred axes and *w*_0_ is the vector of bias terms. We fit the inverse mapping x=*W’r*+*w’*_0_ by ridge regression.

Decoding quality was assessed with four metrics:

1. *R*^2^ **per feature dimension**

For each of the 20 feature dimensions, the coefficient of determination was computed between true and predicted values. For each dimension *d*,

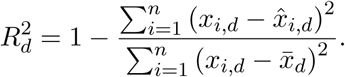

We report the average across all stimulus embedding dimensions, 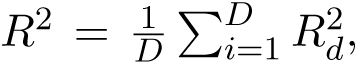 unless otherwise noted.

2. **Screening accuracy**

For each image *i*, the probability of correctly identifying the target among *k* distractors was computed analytically. Let 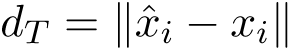be the Euclidean distance between the predicted and true feature vector for image *i*, and let *m* be the number of non-target images 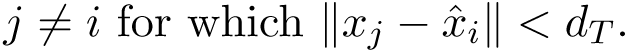 With *N* − 1 eligible distractors drawn without replacement, the probability of a correct identification when *k* distractors are presented is 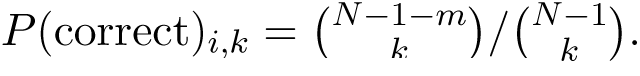 Accuracy curves were obtained by sweeping *k* from 1 to *N* – 1 and averaging across images.

3.**Normalized reconstruction distance**

For each image *i*, the reconstruction distance 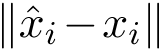 was divided by the mean distance from the prediction to all non-target images, 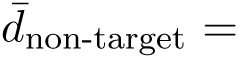 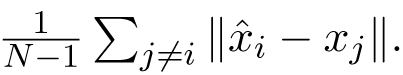 Values below 1 indicate better-than-chance reconstruction.

4. **Permutation test**

The significance of reconstruction performance was evaluated using an empirical *p* value derived from a permutation test. During each permutation, the stimulus identity of each population response vector was shuffled. 10-fold cross-validated decoding as described above was then repeated for the permuted dataset and evaluated using the mean *R*^2^ across feature dimensions. We then use

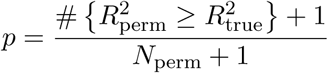

#### 6.5.7 Measuring homogeneity of single-neuron populations

We quantify similarity between two unit-norm preferred axes *u, v* ∈ R^20^ as *θ_uv_* = arccos *u*^⊤^*v* ∈ [0^◦^, 180^◦^]. Using this metric, 0^◦^ denotes perfectly correlated predicted responses, 90^◦^ denotes perfectly uncorrelated responses, and 180^◦^ denotes perfectly anticorrelated responses. To find the homogeneity of a population, we take the average value of this metric over all unique pairs of axes in the population (Fig. 3B-C).

When measuring the homogeneity of the response vectors in a population (Fig. 3D-E), we quantify similarity between the response vectors as the absolute value of the Pearson correlation between the response vectors. We then quantify the homogeneity of the population as the average similarity between all unique pairs of neurons.

When constructing between-channel null distributions for population homogeneity (Fig. 3B,D), we perform 1000 random draws of pairs of neurons with the restriction that the neurons must be selected from different channels.

#### 6.5.8 Estimating single-neuron basis

For a population of *n* neurons with unit-normalized axis vectors *W* ∈ R*^n^*^×^*^d^*, we estimated the subspace spanned by the population in feature space via the thin singular value decomposition of *W ^T^*:

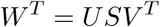

where *U* ∈ R*^d^*^×min(^*^n,d^*^)^ contains the left singular vectors, and *S* contains the corresponding singular values.

When estimating subspaces for comparison with LFP channels (Fig. 3C), we retain the same number of singular vectors as neurons in the population (*n*) and thus keep *U*_:,1:*n*_. This provides us with an orthonormal basis for the population. Given the possibility of clustering of axes within a population, and the error inherent to fitting a preferred axis, it is possible that some of the retained singular vectors capture noise rather than a dimension of image space well represented by the population. We do this to be as generous as possible in our comparison to LFP, as the addition of the extra vector(s) can only increase the similarity between LFP and the single-neuron subspace under the metrics we use for comparison.

For populations larger than 20 neurons (Fig. 3F-H), we keep up to the estimated effective dimensionality of the population. Effective dimensionality *k* of the single-neuron subspace was defined as the minimum number of singular values whose cumulative squared energy reached 99% of the total:

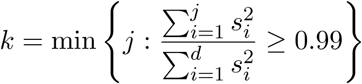

The retained columns *U*_:,1:*k*_ formed an orthonormal basis for the single-neuron population’s subspace in image feature space.

#### 6.5.9 Similarity between LFP axis and a single-neuron subspace

For a population of *n* single neurons whose preferred axes have orthonormal basis *Q*, we measure the similarity of the unit-norm LFP axis *w* using the angle 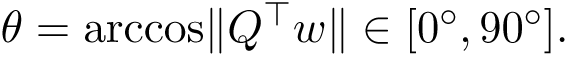 This is the angle between *w* and its orthonormal projection onto the span of *Q* and, equivalently, the smallest angle between *w* and any vector within the span of *Q*. Since the features of our image space are whitened by PCA, cos *θ* is the multiple correlation between the response predicted by the LFP axis and the best possible linear combination of the responses predicted by the axes of all neurons within the population of single neurons. Small *θ* indicates that the features modulating the LFP response are largely a linear combination of those modulating single-neuron responses, while *θ* = 90^◦^ indicates LFP response is modulated by orthogonal changes in image features.

We test the effect of homogeneity on the similarity of the LFP axis and the single-neuron subspace using a linear mixed effects model. Formally, for electrode *j* with random interecept *u_j_* and population z-score *z*(·), we fit

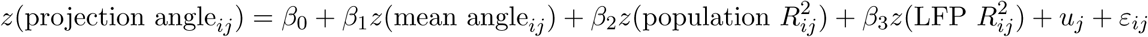

and assess significance on the basis of *β*_1_. When testing the significance of the relationship between our ability to predict LFP from the neurons on a channel and the mean pairwise correlation between the neurons’ responses, we fit

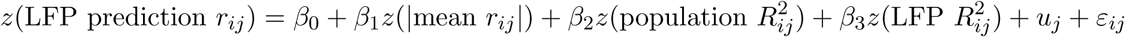

and assess the significance of the relationship on the basis of *β*_1_. *R*^2^ values were floored at 0 to avoid arbitrarily negative values.

#### 6.5.10 LFP augmented decoding

To test whether the geometric relationship between LFP axes and the single-neuron subspace predicts the information gained from augmenting a single-neuron population with LFP channels, we performed the following procedure.

For each base population size *n* ∈ {20, 40, 60, 80} neurons, we drew 1,000 random samples (without replacement) from the pool of all axis-tuned neurons. For each draw:

1. The base single-neuron population was decoded as described above, and the single-neuron subspace was estimated from its axis vectors.
2. The principal angle from every available axis-tuned LFP channel’s axis to the base subspace was computed. LFP channels were then ranked by angle.
3. For each addition size *k* ∈ {20, 40, 60}, two augmented populations were formed:

- **on-subspace**: the *k* LFP channels with the smallest angles to the single-neuron subspace (most aligned).
- **off-subspace**: the *k* LFP channels with the largest angles (most divergent).
4. Each augmented population (base neurons + selected LFP channels) was decoded using the same Ridge regression procedure, and all three metrics (*R*^2^, screening accuracy, normalized reconstruction distance) were recorded. The combined subspace dimensionality was also computed from the concatenated axis matrix.

#### 6.5.11 First-Level GLM

First-level GLM analyses were conducted for each participant using nilearn v0.13.1 [79] on functional data preprocessed with the pipeline described in 6.3.3 in the FreeSurfer-generated fsnative space. No spatial smoothing was applied. Analysis was restricted to vertices on the bilateral ventral temporal surfaces of the brain within the “fusiform”, “inferiortemporal”, “parahippocampal”, and “lingual” parcels of the patients’ native-space Desikan-Killiany atlas generated during Freesurfer reconstruction. We further restricted the vertices analyzed to those with tSNR values greater than or equal to 40 across all runs. A separate general linear model was fit to each vertex for each run, with regressors for each stimulus category (faces, bodies, objects, plants, and hands). Scrambled-image blocks served as an implicit baseline and were not explicitly modeled. One-back probe trials were not modeled separately. Given the block design, each regressor was constructed by convolving a boxcar function spanning the duration of each stimulus block (16 s) with the canonical Glover hemodynamic response function and its temporal derivative [**?**]. No temporal drift model was applied; low-frequency signal components were addressed through nuisance regression. Slice timing correction was not performed.

Nuisance regressors included six each anatomically separated aCompCor white matter and CSF components [**?**], mean WM, mean CSF and a whole-brain global signal regressor, six rigid-body motion parameters, and fMRIPrep’s discrete-cosine high-pass confound. Volumes with a standardized DVARS exceeding 1.5 or framewise displacement exceeding 0.5mm, along with any remaining segments shorter than 5 contiguous volumes, were censored prior to model estimation [**?**].

Run-level models were fit separately for each of the three runs per participant. To obtain patient-level parameter estimates, run-level data were pooled by concatenating the design matrices from all three runs into a single block-diagonal design matrix, which was fit as a single general linear model. Residual autocorrelation within each run was modeled using a first-order autoregressive [AR(1)] process, estimated separately per run; runs were assumed to be mutually independent, yielding a block-diagonal residual covariance structure. Parameter estimates and their associated statistics thus reflect a fixed-effects combination across runs, with no additional variance component attributable to between-run variability.

For each stimulus category, a localizer contrast was defined as the activation for that category minus the mean activation across the remaining non-scrambled categories (e.g., faces *>* mean[bodies, objects, plants, hands]). These contrasts were used to identify category-selective cortical regions for visualization purposes.

#### 6.5.12 fMRI response extraction at electrode positions

To relate single-unit tuning properties to the local fMRI signal, we extracted vertex-based fMRI responses in the vicinity of each electrode. Per-category *β* maps were taken from the patient-level first-level GLM described above (6.5.11) and used to compute a preference score for each vertex. At vertex *v*, for each category *c* ∈ {faces, plants, objects}, we calculate *β̃_c_* = *β_c_* − (1/3) (*β*_faces_ + *β*_plants_ + *β*_objects_). This provides a measure, in units of percent signal change, of how strongly a vertex preferred each category relative to the average across categories. We restrict our analysis to faces, plants, and objects because these categories had analogous stimulus sets in our single unit data while hands and bodies did not. *β̃_c_* values were then computed per electrode by intersecting the fsnative white and pial meshes with a spherical radius surrounding the electrode’s location to capture uncertainty about the final location of any given microwire. Vertices were kept if either the white or pial mesh overlapped with the sphere originating at the electrode location, they had a tSNR value of at least 40, and they fell within the Desikan-Killiany mask described in Methods 6.5.11. For each category, the *β̃_c_* scores of these vertices were averaged to yield a preference score for that electrode. The within-category decoding analyses (Methods 6.5.15) instead center across all five categories.

#### 6.5.13 Assessing the relationship between fMRI preference and category selectivity

For each neuron, we calculate the face selectivity index (FSI) for each neuron on an electrode, following the description in Methods 6.5.2, before averaging across neurons to provide a single mean selectivity index per electrode. We then calculate the fMRI face preference for the electrode as described in Methods 6.5.12 using a 3mm sphere. All neurons on all electrodes with at least one neuron and valid fMRI data were included. We assess the significance of the relationship between these quantities by fitting a statsmodels ordinary least squares (OLS) model predicting FSI using fMRI face preference as a main effect. Explicitly, we model

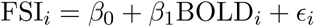

where *i* indexes electrode.

For inference on *β*_1_, we use a restricted wild cluster bootstrap at the patient level because asymptotic standard errors are unreliable with the available number of clusters [**?**]. This was implemented using the Python wildboottest package with Rademacher weights drawn at the patient level, a bootstrap *t* statistic using the CR1 variance estimator (bootstrap_type=“11”), and a 2 sided *p* value using 99,999 replicates. Since the number of clusters was often small, wildboottest instead uses full enumeration of all 2*^g^* Rademacher weight vectors for *g* groups.

#### 6.5.14 Relationship between fMRI and single-neuron activity across categories

To test whether local fMRI responses share a consistent relationship with single-neuron preferences across categories, we fit a statsmodels OLS model to predict fMRI responses from single-neuron responses [**?**]. This analysis was restricted to electrodes with both electrophysiological recordings and paired fMRI data.

For each electrode, fMRI category response was computed using the extraction procedure in Methods 6.5.12 for each of the “faces”, “objects” and “plants” categories.

All neurons on an electrode were included when calculating single-neuron category response. For each neuron on an electrode, we z-scored the firing rates during the image period for those categories. Category-specific single-neuron activity was the mean z-scored response to images of that category, averaged across neurons on the electrode with equal weight per neuron.

We model the relationship as

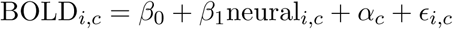

where *i* indexes electrodes and *c* indexes category. *β*_1_ is shared across faces, plants, and objects.

When assessing the significance of *β*_1_, the test against *β*_1_ = 0 required a restricted wild cluster bootstrap at the patient level because asymtotic standard errors are unreliable with the available number of clusters [**?**]. This was implemented using the Python wildboottest package with Rademacher weights drawn at the patient level, a bootstrap *t* statistic using the CR1 variance estimator (bootstrap_type=“11”), and a 2 sided *p* value using 99,999 replicates. Since the number of clusters was often small, wildboottest instead uses full enumeration of all 2*^g^* Rademacher weight vectors for *g* groups.

#### 6.5.15 Category-restricted pseudopopulation reconstruction

We sought to investigate whether fMRI category selectivity of tissue around an electrode predicts how specifically the neurons on that electrode reconstruct images of the corresponding category. stratified by five-category-centered *β* (see “Electrode category betas” below), pooled into pseudopopulations, and we performed a decoding analysis using the same ridge technique discussed previously (Methods 6.5.6). Training and evaluation were restricted to within single categories.

##### Electrode category betas

For these analyses, preferences were centered across all five localizer categories,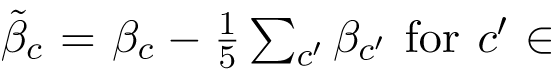 for *c*^′^ ∈ faces, bodies, plants, objects, hands, then averaged over vertices within 3mm of each electrode using the vertex criteria of Methods 6.5.12. Pools were defined only for faces, plants, and objects.Electrodes were included as long as they had at least one neuron and a finite centered *β* per category. We use all 5 rather than 3 categories as no category matching is necessary for this analysis and using the full suite of categories allows us to more specifically identify category preference.

##### Pseudopopulation definition

Every recorded neuron across all sessions was included for a given electrode. Separately for each overlapping category, electrodes were divided into Low or High quantiles for the category if its extracted *β* preference fell below the 30th percentile or above the 70th percentile, respectively. Neurons recorded across all electrodes assigned to a quantile were concatenated into a single pseudopopulation for that category. These steps were repeated independently to produce Low and High pseudopopulations for each category. A separate Full pseudopopulation was defined using all neurons across all electrodes for reference, including those assigned to neither High nor Low pool for a given category.

##### Decoding

Image features were reconstructed for each pseudopopulation using a Ridge regression technique and 10-fold cross validation as described in Methods 6.5.6. For a given group of electrodes and category, the response vectors of all neurons on the selected electrodes were first concatenated. We then selected the subset of population response vectors and image features corresponding to the trials where images of the selected category were shown. Decoding then proceeded as described in Methods 6.5.6.

##### Variance-weighted

*R*^2^ Per-dimension *R*^2^ was computed for each of the 20 PCs of a category’s images as described in Methods 6.5.6. In order to make the scores more comparable across different image sets with different per-dimension variance, we report a variance weighted combination of the per-dimension values:

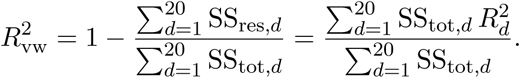

where SS_tot*,d*_ is the sum of squared deviations of feature *d* from its mean on the category’s images, so each component is weighted by its within-category variance. A component with little spread inside the category receives little weight, and vice versa.

##### Permutation test

We report the significance of these decoding experiments using the same permutation test described for standard decoding in Methods 6.5.6 using *R*^2^*_vw_* instead of *R*^2^.

## Supplementary Material

**Table T1:** Electrode MNI locations. MNI coordinates (mm) of each implanted VTC electrode.

| Patient ID | Left VTC MNI coord |  |  | Right VTC MNI coord |  |  |
|  | *x* | *y* | *z* | *x* | *y* | *z* |
|---|---|---|---|---|---|---|
| P73CS | N/A |  |  | 36.06 | −38.29 | −13.78 |
| P75CS | N/A |  |  | 34.12 | −55.84 | −11.08 |
| P76CS | N/A |  |  | 34.96 | −43.33 | −24.04 |
| P77CS | −41.26 | −46.26 | −15.39 | 34.03 | −40.86 | −20.00 |
| P78CS | N/A |  |  | 28.78 | −38.95 | −5.94 |
| P79CS | −31.19 | −28.97 | −24.28 | 47.59 | −29.77 | −24.81 |
| P80CS | −39.73 | −40.46 | −16.97 | 37.15 | −49.70 | −12.93 |
| P81CS | −33.27 | −61.10 | −13.95 | 29.14 | −61.91 | −7.52 |
| P82CS | −36.95 | −40.17 | −17.92 | 40.58 | −42.64 | −17.30 |
| P84CS | −31.36 | −46.56 | −16.80 | 35.91 | −31.69 | −25.32 |
| P85CS | −39.76 | −41.34 | −24.80 | N/A |  |  |
| P86CS | −33.16 | −40.89 | −22.33 | 28.86 | −77.30 | −10.03 |
| P87CS | −44.08 | −51.67 | −23.83 | 36.87 | −48.95 | −20.19 |
| P88CS | −43.60 | −45.15 | −18.00 | 39.66 | −47.79 | −15.25 |
| P92CS | −34.38 | −41.74 | −23.60 | 38.30 | −34.42 | −20.74 |
| P93CS | −41.03 | −34.84 | −27.86 | 39.40 | −38.25 | −25.13 |
| P97CS | −34.90 | −46.17 | −23.04 | N/A |  |  |
| P98CS | −29.91 | −51.42 | −6.03 | 34.67 | −44.49 | −18.27 |
| P99CS | −37.90 | −69.97 | −16.21 | 36.69 | −45.19 | −21.08 |
| P100CS | −30.61 | −42.77 | −19.00 | 31.64 | −48.53 | −19.00 |
| P102CS | −30.24 | −40.73 | −24.12 | 36.77 | −35.86 | −21.28 |
| P103CS | −36.19 | −34.78 | −20.27 | 30.79 | −47.70 | −18.67 |
| P105CS | −31.10 | −49.41 | −18.94 | 35.59 | −43.73 | −20.00 |
| P106CS | −31.64 | −39.12 | −22.09 | 35.14 | −38.09 | −19.31 |
| P108CS | −38.89 | −31.94 | −20.71 | 41.72 | −33.51 | −23.53 |
| P110CS | −41.90 | −32.87 | −20.20 | 41.72 | −33.51 | −23.53 |
| P111CS | −33.76 | −40.43 | −19.03 | 36.57 | −36.11 | −24.32 |
| P114CS | −36.54 | −40.41 | −20.48 | 40.04 | −36.62 | −14.51 |
| P115CS | N/A |  |  | 40.60 | −49.00 | −15.61 |

**Table T2:**
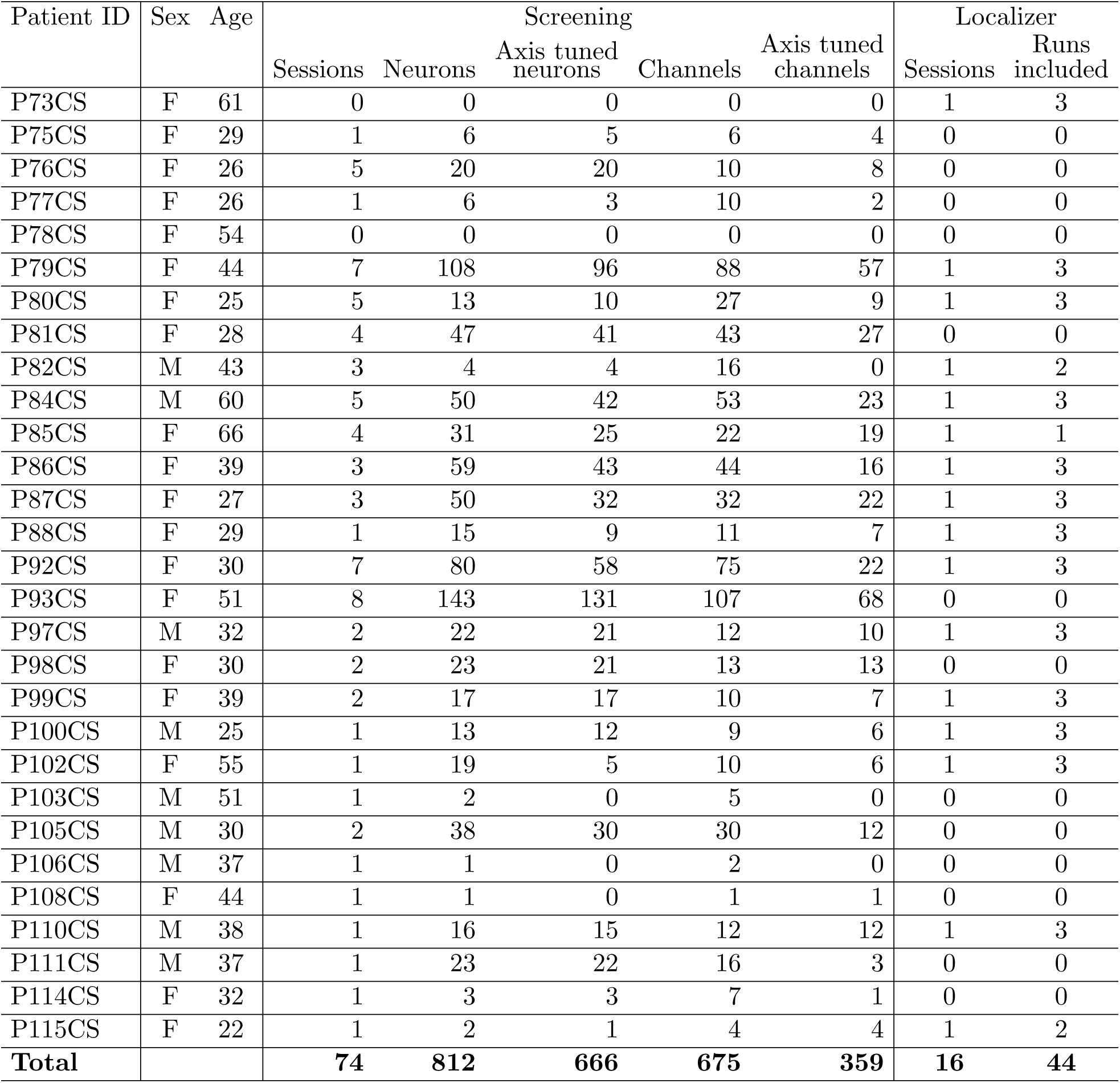
Number of single neurons, LFP channels, and fMRI scans collected. Breakdown of single neurons, channels, and BOLD fMRI data collected by patient. Selection criteria for neuron or channel inclusion and designation as “axis-tuned” is detailed in Methods 6.4. Channels were treated as separate for reporting if recorded during different sessions. All patients underwent 0 or 1 fMRI session, and “included runs” denotes the number of runs that passed quality control per patient after preprocessing.

---

**Figure S1:**
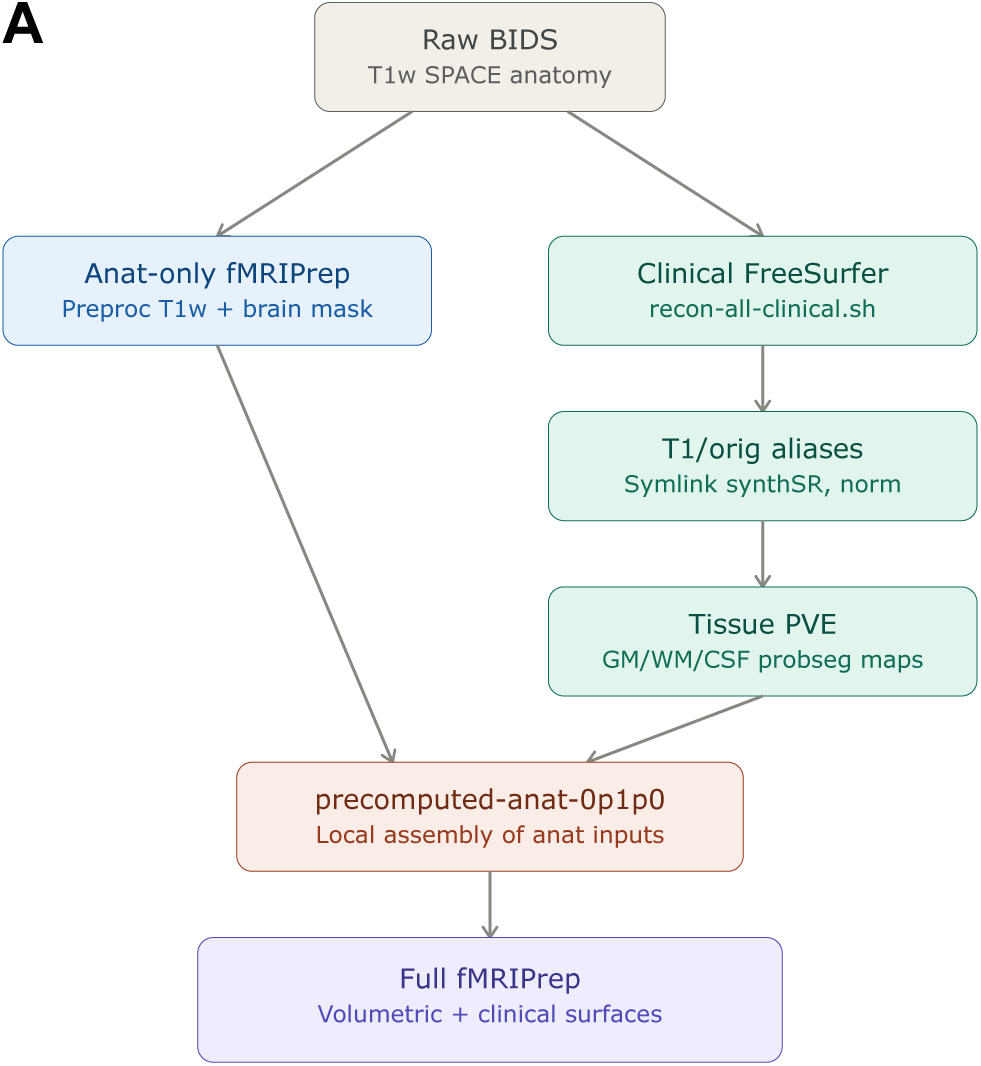
Anatomical and functional preprocessing workflow. Graphical depiction of preprocessing workflow described in Methods 6.3.3. For each patient, we run two separate pipelines starting from the anatomical T1w image. The anatomical fMRIPrep run (blue) ingests only the T1w anatomical image and performs fMRIPrep’s standard anatomical workflow. We retain the inhomogeneity-corrected T1w image and the brain mask computed from this pipeline. In parallel, we run a clinical FreeSurfer pipeline based on the recon-all-clinical pipeline. We first run recon-all-clinical.sh, which ingests the patient’s original T1w image and produces a recon-all-like derivatives directory containing preprocessed anatomical images, volumetric segmentations, and fitted surfaces. In order to compensate for deviations from the expected recon-all output structure, we symlink the missing files to their equivalent output volumes from the clinical pipeline (see Methods 6.3.3). We then compute appropriate probabilistic segmentations for each of the necessary tissue types by running mri_compute_volume_frations, which ingests the outputs of recon-all-clinical. We then register our FreeSurfer derived surfaces and probabilistic segmentations to the fMRIPrep grid and assemble all precomputed anatomical derivatives into a single folder. Finally, we run fMRIPrep on the anatomical and functional data, supplying the functional data, precomputed anatomical derivatives, and recon-all-clinical outputs. This run of fMRIPrep is configured with --fs-no-resume to ensure the precomputed surface reconstructions are used as supplied.

**Figure S2:**
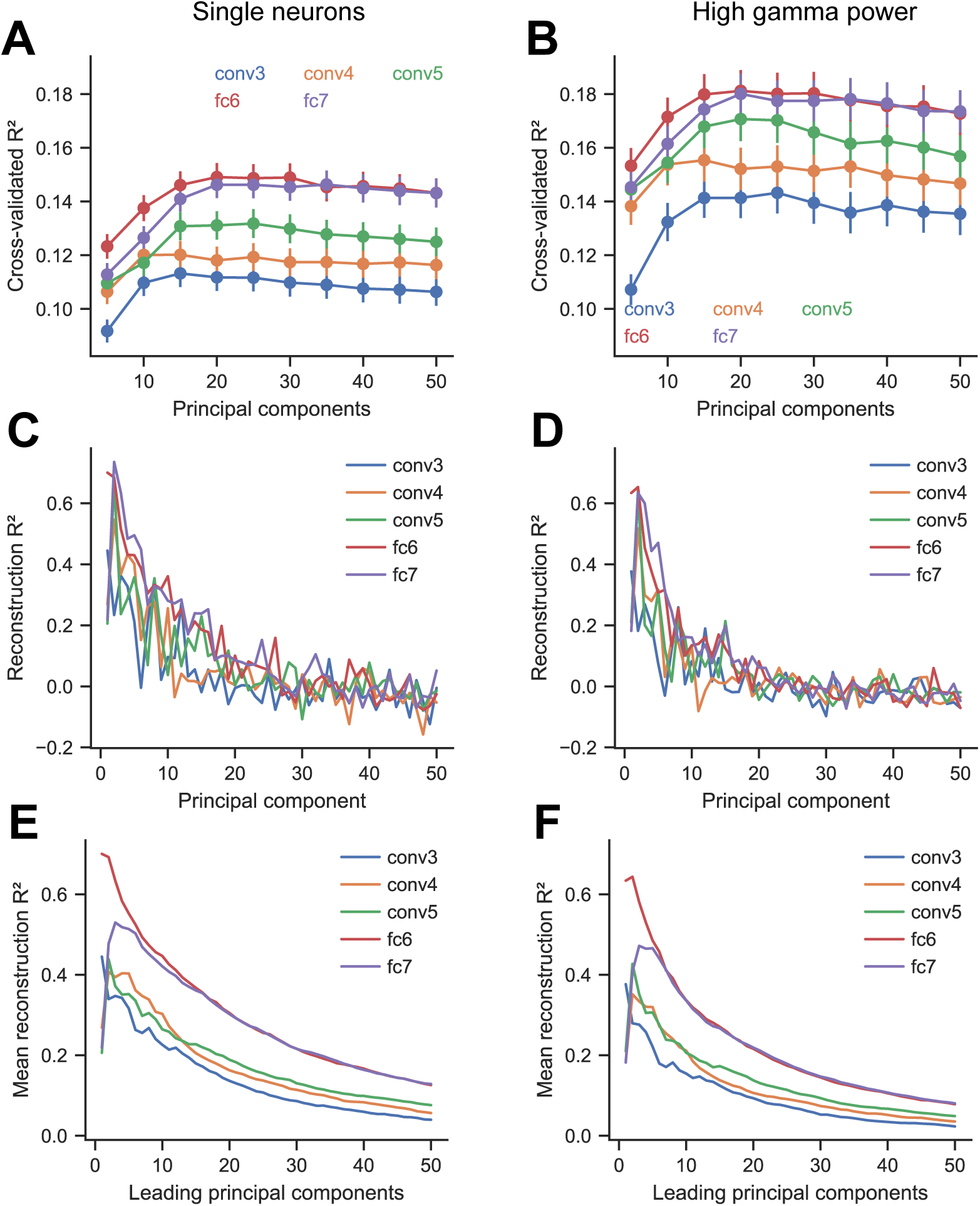
Comparison of AlexNet layers and embedding dimensionality. To confirm our choice of AlexNet layer and leading 20 PCs, we swept over a selection of similar AlexNet layers (conv3, conv4, conv5, fc6, and fc7) and choices of principal component count. Results are shown for axis-tuned single neurons (n=666) in the left column and axis-tuned HGP (n=359) in the right column. **(A-B)** For each neuron or LFP channel, we fit preferred axes using leading PC counts of {5, 10, 15*,…,* 50}. We report the mean *R*^2^ across neurons (left) and channels (right) computed using 10-fold cross-validation over our image set. We find that the leading 20 PCs of AlexNet are the optimal choice to predict the activity of both our single neuron and LFP populations (LFP mean *R*^2^ = 0.18, single neuron mean *R*^2^ = 0.146). **(C-D)** We also measure the accuracy with which our single neuron (left) and LFP (right) populations facilitate reconstruction of feature dimensions across layers. We fit ridge regression models separately for each population as described in Methods 6.5.6. Per-dimension prediction quality is variable by individual PC, but we found that reconstruction of features from fc6 and fc7 was generally best. Quality of reconstruction decreased with PC rank, and was often near 0 past PC20 for both populations (min 0.025, max 0.013). This indicates the populations hold relatively little information about features beyond PC20, regardless of layer choice. Of note, PC1 of image space was well predicted only for fc6 regardless of the population used. **(E-F)** same as **(C-D)** but cumulative mean for each leading PC count.

**Figure S3:**
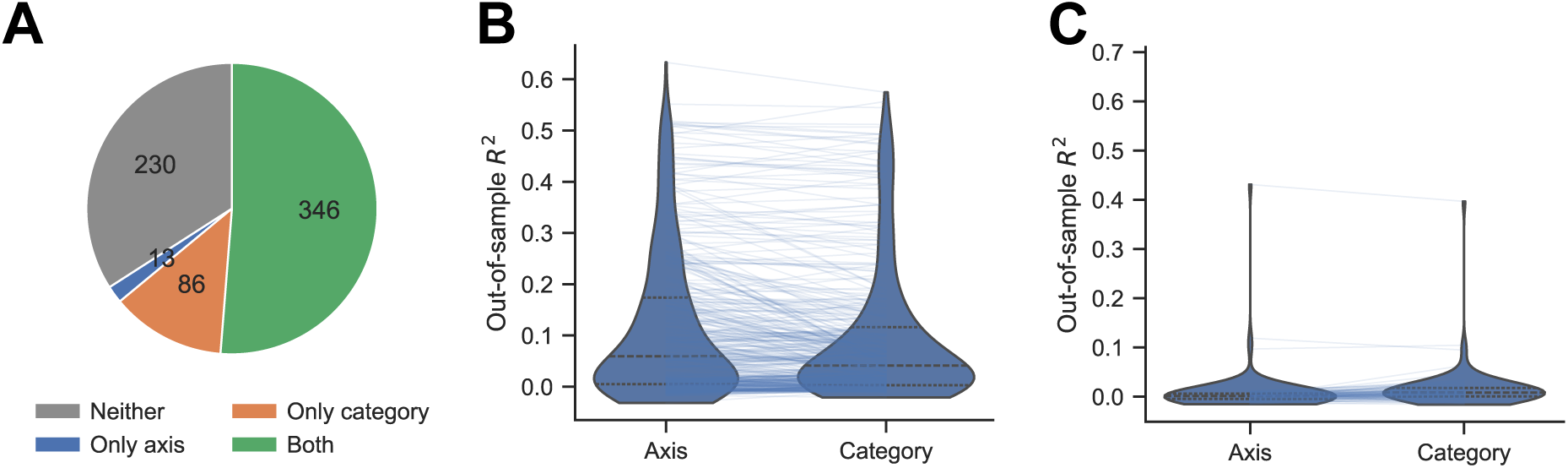
Axis tuning explains LFP response better than category tuning. To ensure our axis model did not miss significant tuning in the population of channels we record, we compare the axis model to a category response model. Channels were designated as axis tuned using the criteria in Methods 6.5.4 and were independently designated as category tuned if a one-way Welch ANOVA, using the category of the image presented during each trial, was significant with *p <* 0.05. To assess the goodness of fit of both models, we used 10-fold cross validation with training and test sets stratified by category to ensure comparable ratios of each category of image in the training set. For each channel, we fit a ridge regression model using the leading 20 PCs of image space and a separate ridge regression model that used a 5d category vector with a 1 indicating the category the image belonged to and 0s elsewhere (identical to the specification of category in a one-way ANOVA). **(A)** Proportion of channels that demonstrated no tuning (gray), axis tuning only (blue), category tuning only (orange), or both axis and category tuning (green). We find that almost all (346/359) channels that demonstrate axis tuning also demonstrate category tuning. Of the 432 channels that met our criteria for category tuning (Welch ANOVA with *p <* 0.05), 86 do not show axis tuning. **(B)** Cross-validated *R*^2^ for 346 channels exhibiting both axis and category tuning. Of these, we find that the axis model (median *R*^2^ = 0.15, IQR [0.07, 0.28]) generally predicted LFP responses better than the category model (median *R*^2^ = 0.11, IQR [0.05, 0.22]). We found a significant difference between the two at a population level (Wilcoxon signed-rank *W* = 15, 323, *p* = 3.00 × 10^−15^). **(C)** Cross-validated *R*^2^ for channels demonstrating category but not axis tuning (n=86). While the category model fit better than the axis model at the population level (Wilcoxon signed-rank *W* = 729, *p* = 8.86 × 10^−7^), we find that the channels are generally predicted poorly by both the axis model (median *R*^2^ = 0, IQR [-0.01, 0.01]) and category model (median *R*^2^ = 0.01, IQR [0, 0.02]).

**Figure S4:**
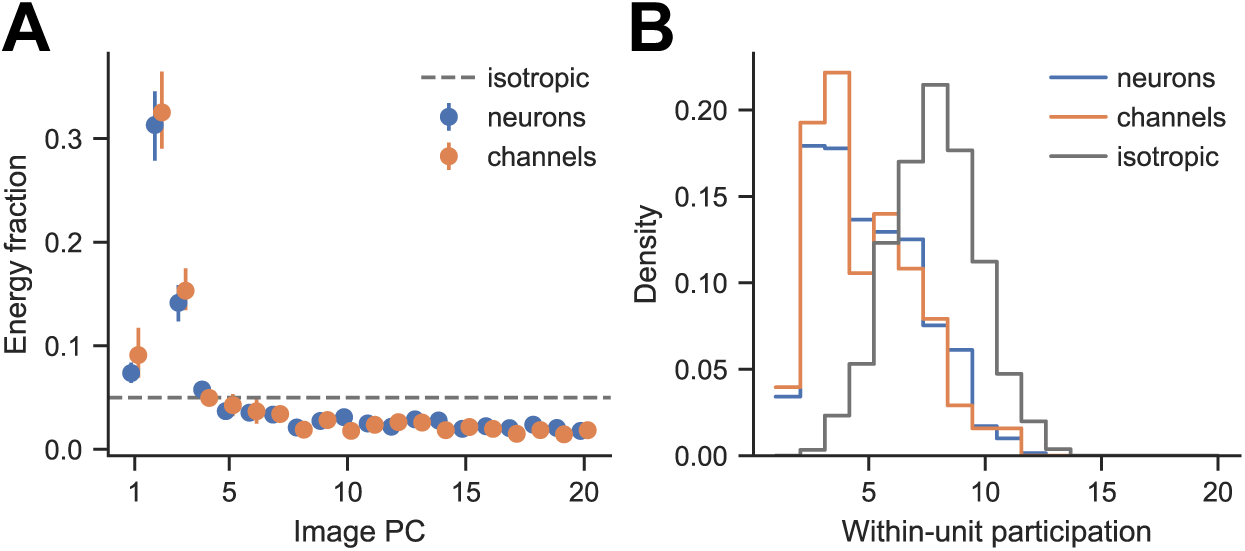
Coverage of image space is similar between LFP and single-neuron axes. For a unit-normed axis *v* ∈ R^20^, *E_i_* = *v*^2^ is the fraction of *v* that lies in *PC_i_*. Note that, for a unit-normed axis, 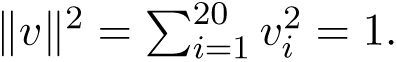. **(A)** Fraction of total energy assigned to each PC of image space. This is analogous to the fraction of total channels worth of tuning that lie within each PC. We calculate this by stacking each of our 359 axis-tuned channels’ unit-normed preferred axis into a matrix *W* ∈ R^359×20^. We then have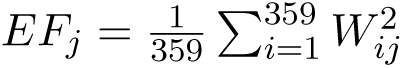 - the average energy assigned to that PC across the population of axis tuned channels. We do the same for our population of neurons (blue). The gray line marks the average energy fraction that would be expected from a population of randomly selected vectors in R^20^. We see that both populations’ axes demonstrate a high concentration on PCs 1-3, with a steep decrease for later PCs, mirroring the per-dimension reconstruction accuracy observed in Fig. S2C-D. **(B)** Histogram showing the distribution of participation ratios calculated for all axis tuned channels and single neurons. We see that participation ratios for axes fit to either neurons (blue) or channels (orange) show more concentrated axes than 1000 randomly selected unit vectors in R^20^ (gray). More detail on participation ratio follows. For a unit-normed axis *v* ∈ R^20^, we know 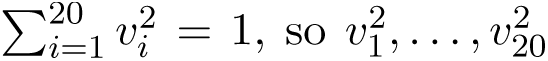 form a discrete distribution where *v_i_*^2^ is the probability of picking dimension *i*. It follows that v*_i_*^4^ =(*v_i_*^2^)^2^ is the probability of picking dimension *i* twice in two draws, and participation ratio 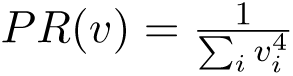 is the inverse of the probability of picking any dimension twice in two draws. For a vector *u*= (1, 0*,…,*0) ∈ R^20^ (i.e. only aligned to a single PC1), *PR*(*u*) = 1. Conversely, for a vector 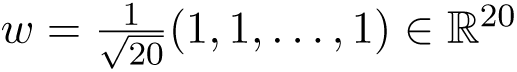 (i.e. evenly distributed across all PCs), *PR*(*w*) = 20.

**Figure S5:**
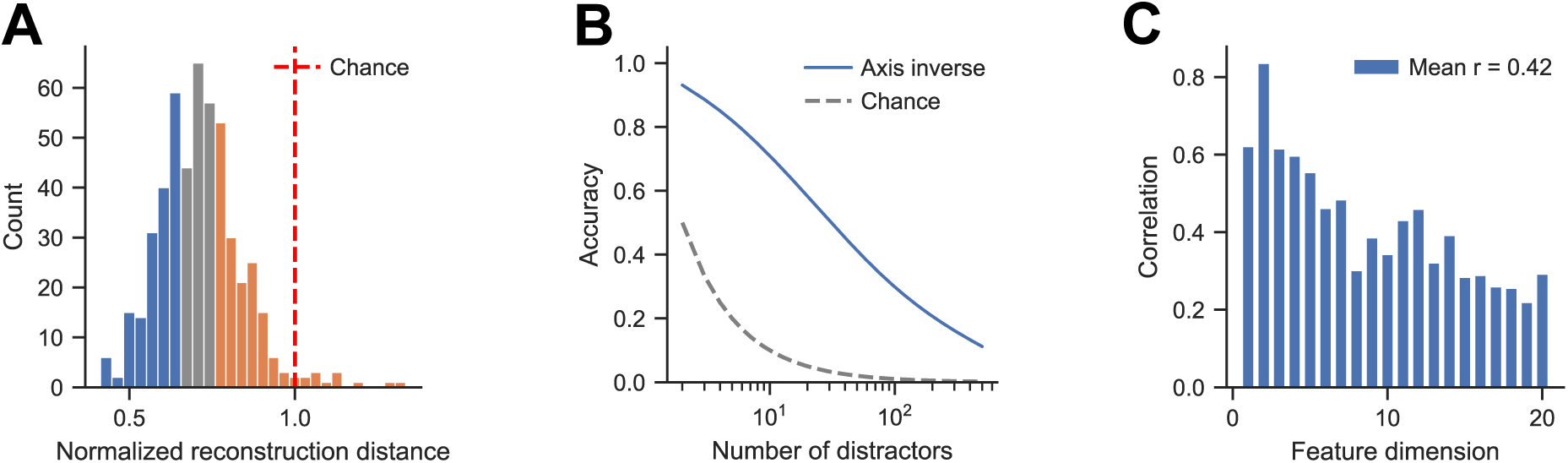
Pseudoinverse-based feature reconstruction (A-C) In addition to the ridge regression model described in Methods 6.5.6, we conducted the same cross-validated reconstruction using the pseudoinverse of the population axes as our decoding model, as specified in [41, 43]. At the population level, the axis model specifies that the responses of all channels, *r* ∈ R*^n^* where *n* is the number of channels in the population, can be described as the multiplication of a stimulus vector *x* ∈ R^20^ with a matrix made up of the channels’ preferred axes stacked together, *W* ∈ R*^n^*^×20^. In full, *r* = *Wx* + *w*_0_, where *w*_0_ ∈ R*^n^* is the vectorized bias terms of the population. We can then invert this relationship such that *x* = *W* ^†^ (*r* − *w*_0_). Before fitting the axes, we standardize both individual neuron firing rates and individual feature dimensions as described in 6.5.4. **(A)** Normalized reconstruction distance computed out of sample for all images in the dataset during cross-validation. A score of 1 indicates the distance between the reconstructed image and the true image shown during the trial is equivalent to choosing a random image from the dataset. We see the same result as Fig 2H - reconstructions are better than chance across the majority of the dataset (mean distance 0.72, 483/500 images *<* 1). **(B)** The mean accuracy of our pseudoinverse reconstruction model across all images using a range of 1-499 distractors. Accuracy for a given reconstruction was determined by whether the reconstruction was closer to the true image than all distractor images as described in Methods 6.5.6. As in Fig 2, we see consistently better accuracy than would be expected by chance across the range of distractor counts. **(C)** Cross-validated Pearson correlation between the true and reconstructed image features. We see strong reconstruction performance across dimensions (mean *r* = 0.42), indicating that LFP axes capture the full range of image features.

**Figure S6:**
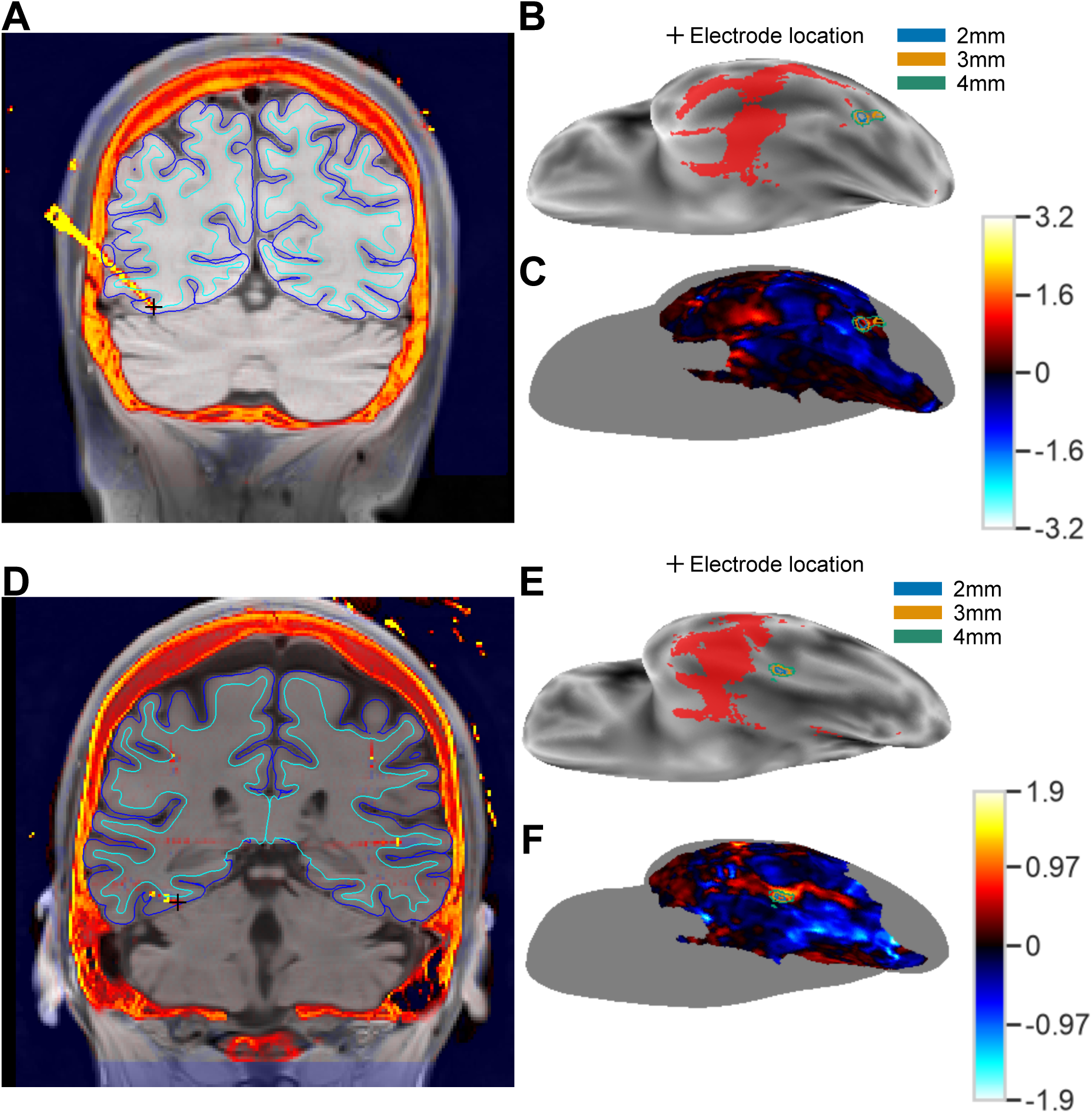
Electrode localization and BOLD extraction (A-C) Example electrode localization and surface BOLD extraction for P99CS. **(A)** Coronal view of T1w image from P99CS with overlaid co-registered CT scan in heatmap coloring. Orientation of scans is neurological. Fitted pial and white matter surface contours are overlaid in dark blue and cerulean, respectively. The implanted electrode can be seen entering the temporal lobe of the left hemisphere with the final location of the wires marked with a black crosshair in the cortical gray matter of the ventral temporal cortex. **(B)** Ventral view of the inflated native left hemisphere mesh. Dark regions indicate sulci. Red ROI shows regions excluded from analysis because the tSNR value was *<* 40 for at least one collected run of the Localizer task. Blue, orange, and green contours show vertices included within 2mm, 3mm, and 4mm spheres surrounding the implant location. **(C)** Ventral view of the inflated native left hemisphere mesh. Each vertex within the analysis ROI (Methods 6.5.11) is overlaid with the difference in *β* coefficient between faces and other categories. Contours show the veritices averaged within a given radius. **(D-F)** Example electrode localization and surface BOLD extraction for P86CS. **(D)** Same as **(A)**. Electrode is less visible because the implant location was anterior to the wire placement and thus cannot be seen in the present slice. **(E-F)** same as **(B-C)**

**Figure S7:**
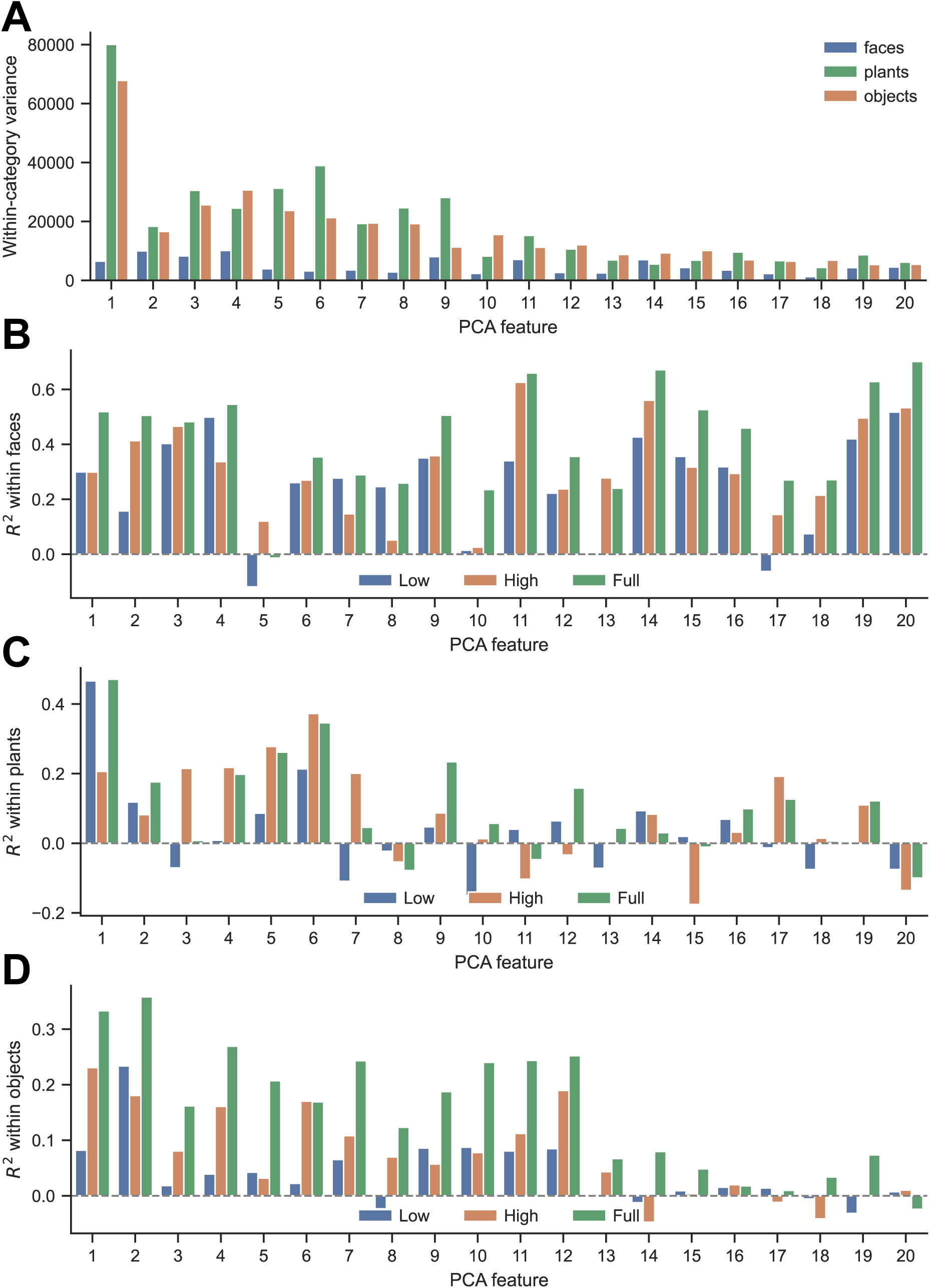
Within category reconstruction by feature. **(A)** Raw variance (a.u.) of each principal component of image space within face (blue), plant (green), and object (orange) image subsets. Face images show less variation than the other two object categories, likely because they have a more stereotyped structure than other categories. Variance for plants and objects is concentrated in the first 10 PCs, with faces demonstrating a more uniform distribution of variance across dimensions. In order to more accurately compare reconstruction accuracy, we control for this difference in our reporting by weighting the average *R*^2^ score across image subsets by the relative variance of each PC (Methods 6.5.15). **(B-D)** Cross validated *R*^2^ score for each dimension of image space after fitting a ridge regression model to predict image features from pseudopopulation spike counts within face, plant, and object image categories. Results averaged across dimensions are shown in Fig 4I. Low *β*, High *β*, and Full pseudopopulations are shown in blue, orange, and green respectively. Across image categories and dimensions, we see that the Low *β* pseudopopulations facilitate reconstruction accuracy often comparable to the other pseudopopulations. **(B)** Per-dimension *R*^2^ scores for the subset of face images. **(C)** Per-dimension *R*^2^ scores for the subset of plant images. **(D)** Per-dimension *R*^2^ scores for the subset of object images.

**Figure S8:**
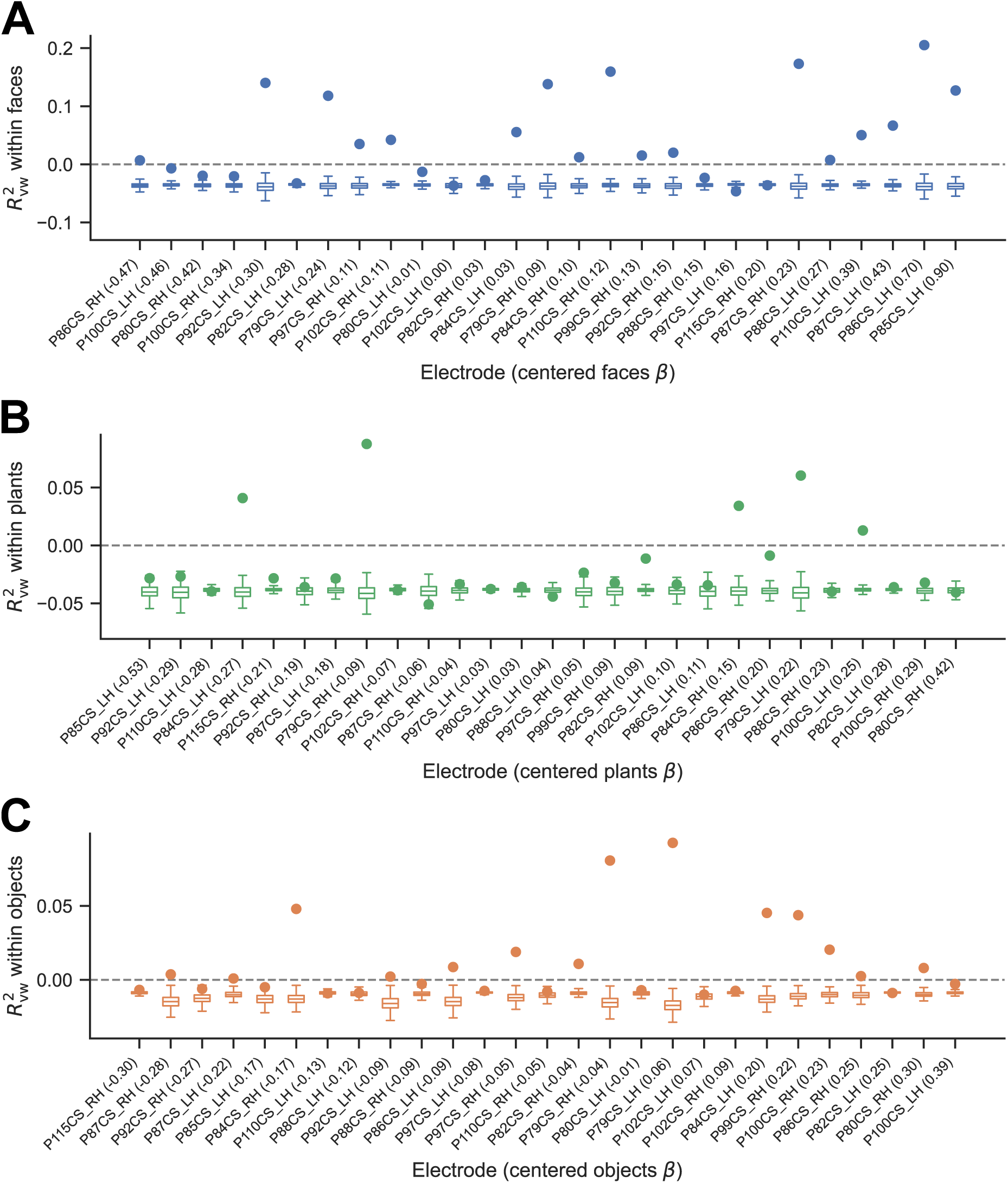
Within-category reconstruction performance per electrode (A-C) We used cross validation to evaluate ridge regression reconstruction of image features within categories (Methods 6.5.15) using pseudopopulations constructed from neurons on individual electrodes. Points indicate mean *R*^2^*_vw_* across dimensions, while boxes show the null distribution computed by permuting the image identities assigned to each trial. Electrodes are ordered left-right by the mean BOLD preference for the given plot’s category extracted from vertices within 3mm of the electrode. Exact values are included in parentheses for each electrode. We find that several electrodes carry enough stimulus information to reconstruct image features within a category despite falling in regions of cortex where BOLD response indicates a preference for other categories. This is most pronounced for face images **(A)**, but we note the existence of similar electrodes for plants **(B)** and objects **(C)**.

